# CMTR2 loss alters splice-site recognition according to the pairing geometry of U1 snRNA

**DOI:** 10.64898/2026.12.13.773745

**Authors:** Hu Cang, Sha Sun

**Author notes:** Correspondence: Hu Cang.

## Abstract

CMTR2 installs cap2 2*^′^*-O-methylation on nucleotide 2 of virtually all mature U1 snRNA in examined human cells, facing intron +7 of the 5*^′^* splice site. Although CMTR2 loss alters splicing in cancer, its exon-targeting rules remain unknown. Here we show that CMTR2 loss reshapes exon skipping according to U1 pairing geometry. Across human and mouse knockouts, embryos and tumours, skipping increases at +7A (A·U) when +6 pairs, an effect roughly doubled in log odds when pairing reaches +8 and reversed at wobble +7G; published 11-nucleotide binding scores capture *<* 1% of reproducible covariance. In bulged sites predicted from +1 to +6 alone, both responses shift to +8, while U1 n.3A>C effects shift from +6G to +7G. Biallelic damaging catalytic-domain variants recapitulate truncations, whereas CMTR1 loss yields no +8 rule. Across tumours and 88,010 RNA-seq runs, this candidate readout confirms CMTR2 deficiency in MDA-MB-231 and links *LUC7L* poison-exon skipping to proteome remodelling.

## Introduction

Recognition of the 5*^′^* splice site by U1 small nuclear RNA (snRNA) initiates spliceosome assembly across eukaryotic genomes ^1–4^. Mammalian 5*^′^* splice sites are highly degenerate: few pair continuously across all 11 nucleotides of the U1 5*^′^* end, and many rely on compensatory interactions, asymmetric bulges, and shifted base-pairing registers ^5–8^. Within this terminal duplex, conserved U1 modifications sculpt local recognition ^9,10^: pseudouridylation at U1 position 5 (Ψ5), for example, stabilizes non-canonical pairing with intronic +4U and reinforces the adjacent +5G–C4 pair ^7^. Yet one of the most prominent chemical marks on U1 snRNA, 2*^′^*-O-ribose methylation of the second transcribed nucleotide (cap2) installed by CMTR2 ^11^ on virtually all mature U1 molecules in examined mammalian cells ^12^, has lacked a sequence-level account of its role in splicing.

Genomic screens recently identified *CMTR2* (formerly *FTSJD1*) as a recurrently mutated tumour suppressor in roughly 4% of lung adenocarcinomas and a potent barrier to *KRAS*-driven lung tumorigenesis ^13–15^. Rare germline *CMTR2* variants associate with lung cancer and melanoma risk ^16^, and CMTR2 loss promotes triple-negative breast cancer metastasis *in vivo* ^17^. *Cmtr2* deletion causes embryonic lethality in mice ^18,19^, and CMTR2 loss triggers widespread exon skipping alongside sensitivity to the RBM39 degrader indisulam and immunotherapy ^15^. Although CMTR2 associates with U1 snRNP and installs U1 cap2 ^12,15^, how losing this single modification selects specific exons, and why bulk sequence logos miss a predictive rule ^15^, has remained open.

The geometry of the U1–5*^′^* splice-site duplex points directly to the answer (Fig. 1a). In a straight alignment, cap2-methylated U1 nucleotide 2 (U2) faces intron position +7, flanked by U1 nucleotide 3 (A3, recurrently mutated in cancer ^20,21^, with n.3A>C favouring +6G ^20^) opposite +6 and cap1-methylated U1 nucleotide 1 (A1, modified by CMTR1 ^22^) opposite +8. Standard splice-site strength models ^23,24^ stop at +6, while 11-nucleotide thermodynamic scores treat base pairing as a monotone scalar sum ^25,26^.

**Figure 1:**
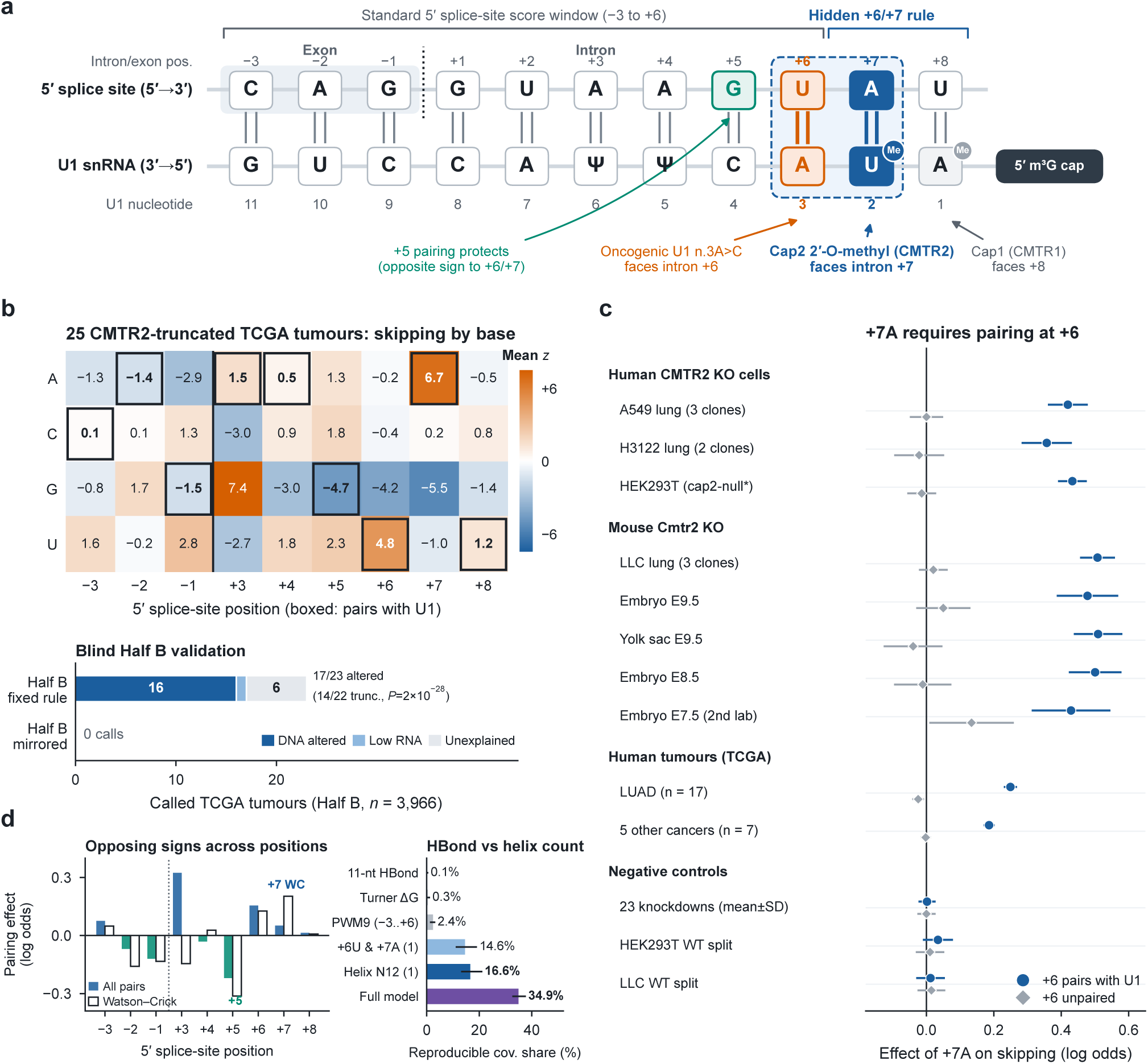
CMTR2 loss uncovers a hidden +6/+7 splice-site recognition rule missed by conventional strength scores. **a**, Geometry of the 11-bp U1 snRNA–5*^′^* splice-site RNA duplex. Cap2 2*^′^*-O-methylation installed by CMTR2 on U1 nucleotide 2 (blue) faces intron position +7, flanked by oncogenic U1 n.3A>C (orange, facing +6) and cap1-methylated U1 nucleotide 1 (CMTR1, facing +8). Conventional splice-site strength metrics truncate at +6. **b**, Top: 5*^′^* splice-site base preferences in 25 CMTR2-truncated TCGA tumours with a raised signature score (mean robust *z* across exons; orange indicates increased skipping; boxes mark U1-pairing bases; vertical line marks exon–intron boundary). Bottom: blind Half B validation (*n* = 3,966 tumours) showing 17 of 23 called tumours with CMTR2 DNA alteration or deep RNA loss (including 14 of the 22 truncating carriers in Half B; one-sided Fisher exact *P* = 2.4 *×* 10*^−^*^28^) and zero mirrored-rule calls. **c**, Effect of +7A on exon skipping conditioned on +6 paired (blue circles) versus +6 unpaired (grey diamonds) across human and mouse CMTR2 knockouts (including cap2-null HEK293T cells, asterisk ^12^), mouse embryos, TCGA tumours with DNA-defined biallelic truncation (*n*, patients), and negative controls (mean *±* s.d. for 23 knockdowns; 95% block-bootstrap CI elsewhere). **d**, Head-to-head comparison with 11-nt binding-strength metrics across 2,529 shared exons. Left: pooled per-position U1-pairing effects (*−*3 to +8, four knockouts) show opposing signs at +5 (protective) versus +6 and +7 (harmful). Right: cross-validated share of reproducible skipping covariance explained by 11-nt HBond (0.1%), Turner Δ*G*_fix_ (0.3%), the 9-nt weight matrix PWM9 (2.4%; MaxEntScan 1.0%, Supplementary Table S3), binary +6U/+7A (14.6%), single-integer continuous-helix count N12 (16.6%), and the full model (34.9%); bars show 4-fold range.

Here we map the sequence and structural rules of CMTR2 loss across human and mouse knockouts, embryos, thousands of tumours, cancer cell lines, and 88,010 archived RNA-sequencing runs. Rather than tracking baseline 5*^′^* splice-site strength, the splicing response to CMTR2 loss follows the local base-pairing geometry of the U1–5*^′^* splice-site duplex: it penalizes canonical Watson–Crick A·U pairs opposite U1 nucleotide 2 while favouring G·U wobble pairs, requires an unbroken terminal helix extending from +6 through +7 and amplifying at +8, and shifts one nucleotide downstream in splice sites predicted to adopt a single-base bulged pairing register.

## Results

### CMTR2 loss uncovers a hidden +6/+7 splice-site recognition rule

To identify 5*^′^* splice-site preferences directly from RNA, we modelled exon skipping and competing 5*^′^* splice-site usage across 7,733 tumours from 18 cancer types in The Cancer Genome Atlas (TCGA) (Fig. 1b). Within each tumour, ridge regression quantified how nucleotides from −3 to +8 influenced splicing relative to other tumours of the same organ; genuine 5*^′^* splice-site shifts act in opposite directions across skipped exons and competing 5*^′^* splice sites, which agreed in 324 of 347 discoveries in the training half (Half A, *n* = 3,767). A distinct multi-organ cluster showed elevated skipping of exons bearing G at +3 or A at +7, precisely the intronic nucleotide facing cap2-methylated U1 nucleotide 2 (Fig. 1a,b). Inspection of exomes confirmed *CMTR2* alterations or deep RNA loss in nine Half A tumours. Applied unchanged to the held-out half (Half B, *n* = 3,966), the same rule called 23 exome-profiled tumours, of which 17 carried *CMTR2* DNA lesions or deep RNA loss, capturing 14 of the 22 truncating-mutation carriers in Half B (one-sided Fisher exact *P* = 2.4 × 10*^−^*^2^^8^; burden-weighted Poisson *P* = 1.2 × 10*^−^*^2^^1^, Methods; Supplementary Table S8), while the mirrored control called zero (Fig. 1b).

Re-analysing published isogenic *CMTR2* knockouts isolated this sequence rule cleanly. In A549 (three clones) and NCI-H3122 (hereafter H3122; two clones) lung cancer lines ^15^, exons with +7A showed sharply elevated skipping (+0.28 and +0.18 log odds; *z* = 11.6 and 4.9), whereas the preceding exon’s 5*^′^* splice site stayed unchanged (*z* = −0.4 and +0.5). Conditioning on intron position +6 exposed an all-or-nothing gate (Fig. 1c): when +6 was U (pairing with U1 nucleotide 3), +7A raised skipping by +0.42 log odds in A549 and +0.36 in H3122; when +6 was unpaired, the +7A effect vanished (0.00 and −0.02). We term this conditional contrast the +6/+7 interaction.

We next tested the fixed +6/+7 interaction in *CMTR2*-knockout HEK293T cells where CLAM-Cap-seq directly demonstrated conversion of U1 snRNA from cap2 to strictly cap1 ^12^. The interaction emerged at full strength (+0.45 log odds, *z* = 14.9; +0.38 to +0.47 per library) and disappeared in split wild-type controls (+0.02, *z* = 0.8; Fig. 1c). The same rule generalized across species, developmental stages, and tissues: mouse Lewis lung carcinoma (LLC) knockouts (+0.49, *z* = 14.2, all three clones), *Cmtr2*-null mouse embryos at E9.5 (*z* = 7.4), E8.5, and yolk sac ^18^, E7.5 embryos from a second laboratory (*z* = 3.3) ^19^, TCGA lung adenocarcinomas (*z* = 19.7), and five other cancer types combined (*z* = 16.0), with tumours defined by DNA alone. Competing 5*^′^* splice sites showed the expected mirror-image sign (*z* = −7.4 and −4.7), and 23 unrelated knockdowns (22 splicing factors plus the m^6^A methyltransferase METTL3) remained flat at zero (Fig. 1c; Supplementary Table S2).

Benchmarking against established splice-site models across 2,529 shared exons explained why conventional metrics and bulk sequence logos ^15^ missed this rule (Fig. 1d; Supplementary Table S3). A 9-nucleotide position weight matrix spanning the −3 to +6 MaxEntScan window (PWM9) captured only 2.4% of reproducible cross-dataset skipping covariance, and MaxEntScan itself ^24^ 1.0%. Extending to full 11-nucleotide binding models captured even less: the 11-nucleotide HBond score ^25^ explained 0.0–0.6% across three cell-line pairs, and Turner-2004 nearest-neighbour free energy ^27^ (Δ*G*_fix_, Δ*G*_free_) stayed below 0.5%. In sharp contrast, a single integer counting continuous base pairs touching U1 nucleotide 2 (0, 1, or 2; denoted N12) captured 16.6% (15.5–16.8% across pairs), and the full sequence-plus-helix model reached 34.9%.

Position-resolved regression revealed why additive strength scores miss this rule (Fig. 1d): after CMTR2 loss, pairing at +5 strongly *protects* against exon skipping (−0.220 log odds, *z* = −20.2; Watson–Crick −0.313, *z* = −27.6), whereas pairing at +6 (+0.155, *z* = +15.5) and +7 (+0.052 all pairs; +0.203 Watson–Crick, *z* = +20.8) *increases* skipping (empirical FDR *<* 5.6 × 10*^−^*^5^). Because strength scores weight every paired position positively (HBond weights +5 nearly fivefold higher than +7), opposing positional signs cancel out (*r* = −0.13). Even data-fitted monotone additive models reached only 9.0% (8.3– 10.6% when G·U is weighted equally to A·U at two hydrogen bonds; 13.3% under empirical GC=3/AU=2/GU=1 tiers) versus 25.6% when positional signs are freed (Supplementary Table S3). Thus, local positional sequence interactions outperform every tested baseline splice-site strength and unmodified-RNA free-energy model, showing that losing a single terminal methyl group perturbs recognition differently from bulk duplex stability.

### Canonical Watson–Crick and wobble pairs invert sign inside a continuous helix

Dissecting all four nucleotides at +7 within +6U exons uncovered a striking sign reversal between canonical and wobble base pairs (Fig. 2a,b). Relative to +7U, exons carrying +7A (canonical A·U) skipped strongly more often after CMTR2 loss, +7C stayed near baseline, and exons carrying +7G (wobble G·U) skipped *less* often. Across six held-out datasets (cap2-null HEK293T, +7A +0.37 vs +7G −0.17; mouse LLC knockouts, +0.42 vs −0.25 across all three clones; mouse E9.5 embryos, +0.36 vs −0.25, and yolk sac, +0.39 vs −0.27; 20 TCGA lung adenocarcinomas, +0.21 vs −0.11; and five other cancers combined, +0.14 vs −0.10), +7G reduced skipping in every dataset (*z <* −4.7 in all six; Fig. 2b). Across all 13 human, mouse, and single-cancer cohorts, +7A was positive in 12 of 13 and +7G negative in 12 of 13 (with a single-patient bladder tumour as the sole exception).

**Figure 2:**
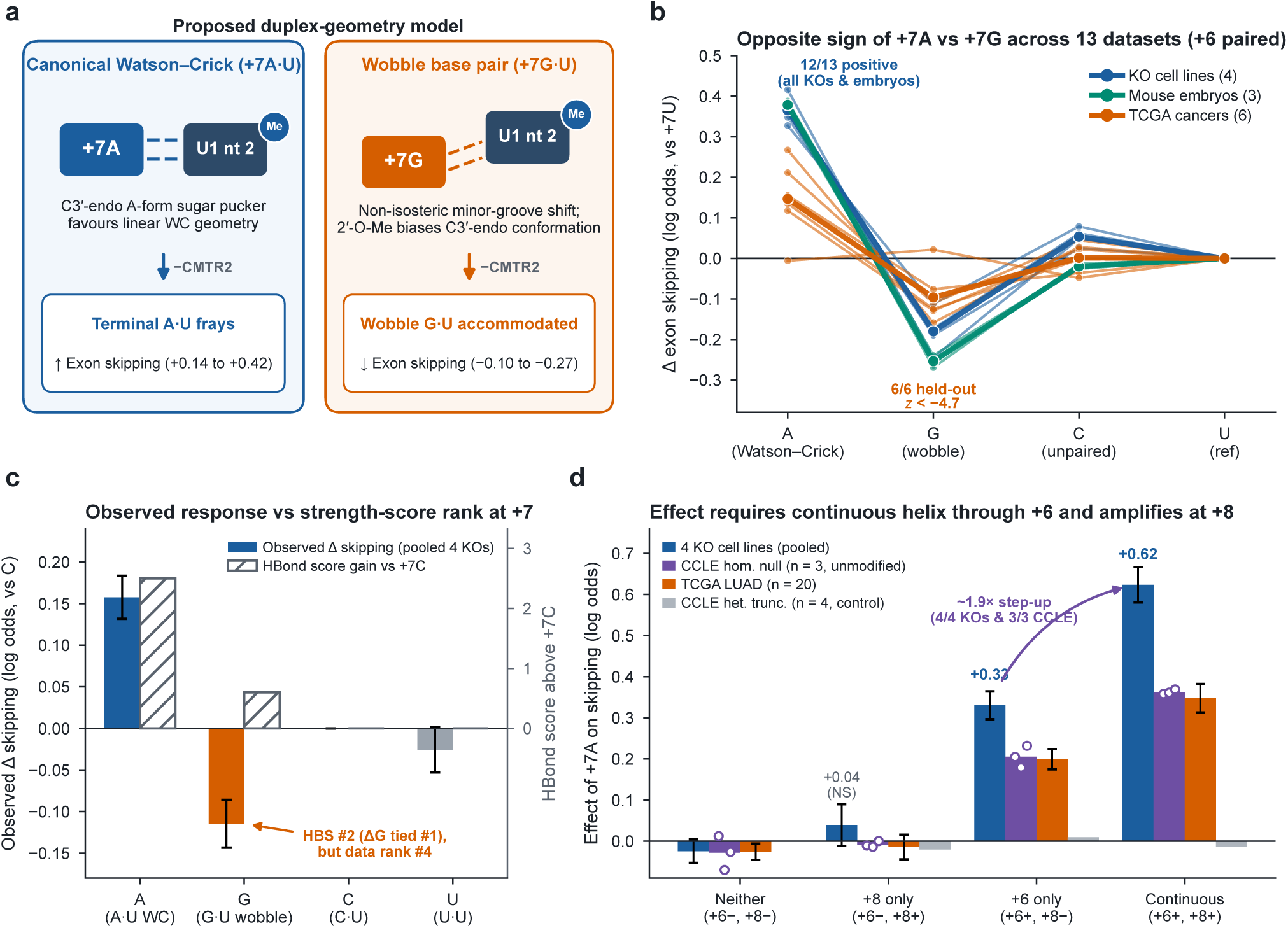
Canonical Watson–Crick and wobble pairs invert sign inside a continuous terminal helix. **a**, Proposed biophysical model of U1 nucleotide 2 pairing geometry. Ribose 2*^′^*-O-methylation biases the sugar toward the C3*^′^*-endo A-form pucker favouring linear Watson–Crick +7A*·*U pairs; losing the methyl group would destabilize terminal A*·*U pairs (increasing exon skipping) while relieving steric constraint on non-isosteric, minor-groove-shifted wobble +7G*·*U pairs (decreasing skipping). **b**, Change in exon skipping by base at +7 (within +6U exons, relative to +7U) across 13 datasets: four knockout cell lines (blue), three *Cmtr2*-null mouse embryo tissues (teal), and six TCGA cancer types (orange); bold lines indicate group means. All six held-out datasets gave negative +7G estimates (*z < −*4.7). **c**, Observed response versus baseline strength-score ranking at position +7. Pooled observed skipping shifts relative to +7C (solid bars, 95% CI; A *>* C *≈* U *>* G) oppose 11-nt HBond score gains above +7C (hatched bars; A *>* G *>* C = U; Turner Δ*G*_fix_ ties G with A at *−*14.0 kcal mol*^−^*^1^). **d**, Four-rung continuous-helix ladder for +7A stratified by flanking pairs at +6 and +8 across four pooled knockouts (blue, 95% CI), three unmodified CCLE homozygous-null lines (purple, individual lines shown as open circles), 20 TCGA lung adenocarcinomas (orange), and four heterozygous-truncated CCLE lines (grey control). Pairing at +8 alone across a break at +6 has no effect (+0.04, NS), whereas extending an unbroken helix from +6 to +8 amplifies the log-odds effect 1.82–2.07-fold in knockouts (+0.33 to +0.62 pooled) and 1.59–2.02-fold in CCLE.

This polarity departs from the baseline strength-score ranking at +7 (Fig. 2c). Across pooled knockouts relative to +7C, observed skipping ranked A (+0.158*, z* = +11.9) *>* C (0) ≈ U (−0.026) *>* G (−0.115*, z* = −7.8). Yet 11-nucleotide HBond ranks A (23.8) *>* G (21.9) *>* C = U (21.3), and Turner-2004 Δ*G*_fix_ ties G with A as the tightest-binding nucleotide (−14.0 vs −9.7 kcal mol*^−^*^1^ for C). In our proposed biophysical model, both A·U and G·U form two hydrogen bonds, but 2*^′^*-O-methylation biases the ribose toward the C3*^′^*-endo pucker of canonical A-form RNA helices ^28,29^, favouring linear Watson–Crick A·U geometry (Fig. 2a). Because a G·U wobble pair shifts guanosine into the minor groove, removing the cap2 methyl group would relax the terminal backbone so that canonical A·U pairs fray more readily while wobble G·U pairs are better accommodated.

Stratifying +7A exons by both flanking pairs (+6 on the helix interior and +8 at the distal terminus) revealed directional propagation along a continuous helix (Fig. 2d; Supplementary Table S4). Pooled across all four knockouts, +7A stayed near zero when neither flank paired (−0.025 ± 0.015) or when +8 paired alone across a break at +6 (+0.039 ± 0.026, *z* = 1.5). Closing the inner pair at +6 switched the effect on (+0.330 ± 0.017, *z* = 19.1), and extending the unbroken helix one base further to +8 amplified the log-odds effect 1.82–2.07-fold across knockouts (+0.624 ± 0.022; direct +8-extension gain +0.293 ± 0.028, per-line difference pool +0.306, 95% CI [+0.252, +0.360]). The identical four-rung ladder emerged in TCGA lung adenocarcinomas (−0.026, −0.015, +0.199, +0.348; 1.74×) and in three genetically unmodified Cancer Cell Line Encyclopedia (CCLE) lines ^30^ carrying endogenous homozygous *CMTR2* truncations (−0.028, −0.008, +0.205, +0.363; 1.59–2.02×, *P* = 0.011), while heterozygous truncated lines stayed flat across every rung (Fig. 2d). Only a continuous helix running from the duplex interior through U1 nucleotide 2 senses cap2 loss.

### Shifting the pairing register moves both canonical and wobble effects by one nucleotide

Human 5*^′^* splice sites provide a stringent sequence test of whether this rule belongs to U1 nucleotide 2 rather than fixed intronic coordinate +7: many splice sites pair with U1 in a shifted register in which one pre-mRNA nucleotide at +4, +5, or +6 bulges out of the duplex ^6,7^. Bulging one pre-mRNA base slides every downstream intronic nucleotide one position relative to U1, placing intron +7 opposite U1 nucleotide 3 and intron +8 directly opposite cap2-methylated U1 nucleotide 2 (Fig. 3a). Under a U1-geometry mechanism, both canonical enhancement (+A) and wobble protection (+G), together with their inner-neighbour (+7U) gate, are predicted to shift from +7 to +8.

**Figure 3:**
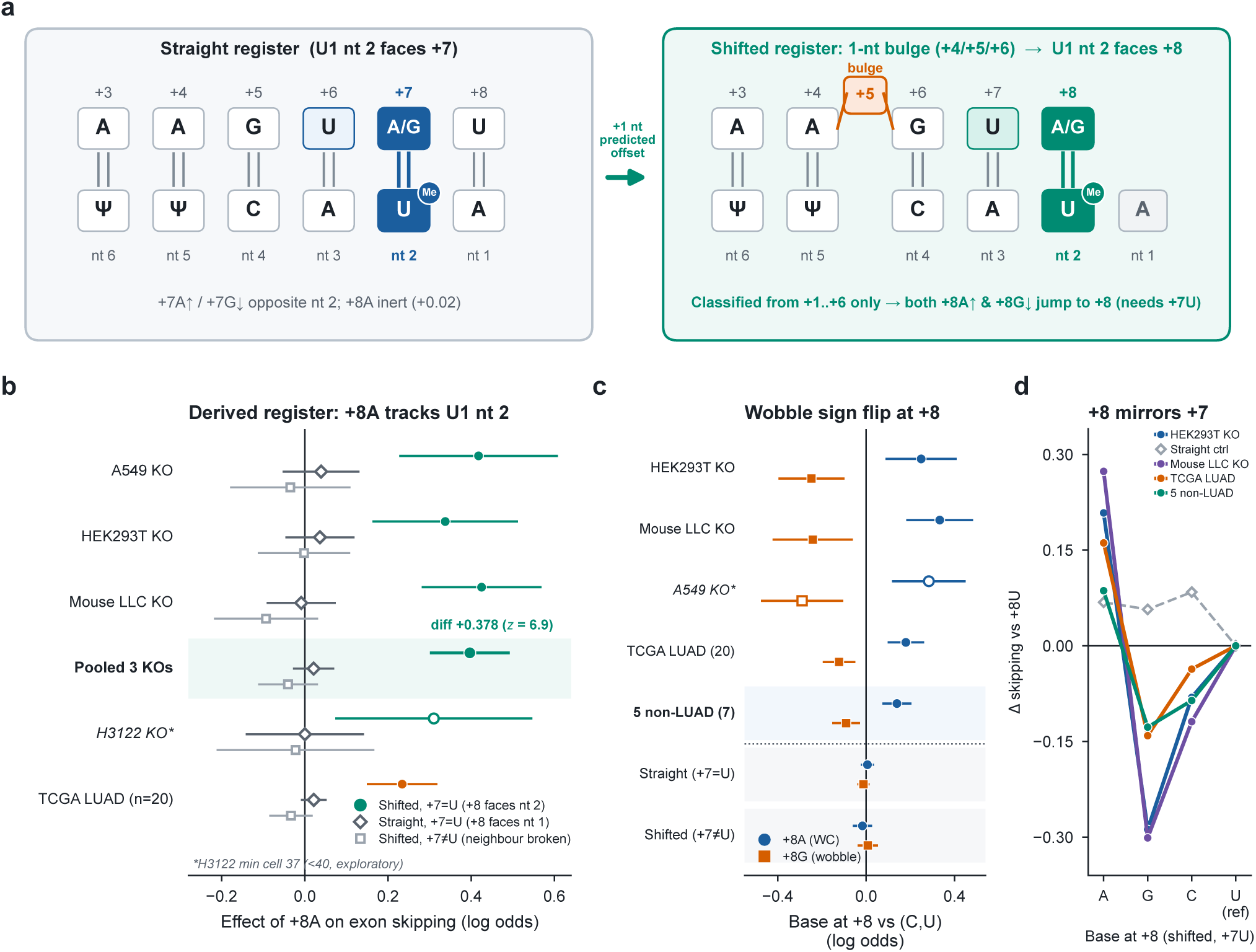
Shifting the U1 pairing register moves both canonical and wobble effects from +7 to +8. **a**, Schematic of the predicted register shift. In straight-register sites (left), cap2-methylated U1 nucleotide 2 faces intron +7. When a single pre-mRNA nucleotide at +4, +5, or +6 bulges out (right, classified strictly from positions +1 to +6), downstream bases are offset by one nucleotide so U1 nucleotide 3 faces +7 and methylated U1 nucleotide 2 faces +8. **b**, Effect of +8A on exon skipping under the alignment-derived bulge classifier across A549, cap2-null HEK293T, mouse LLC knockouts, pooled three testable knockouts (diff +0.378 *±* 0.055, *z* = 6.9), exploratory H3122 knockouts (open symbol, minimum cell *n* = 37 *<* 40), and 20 TCGA lung adenocarcinomas. Circles: shifted register with +7U; diamonds: straight register with +7U; squares: shifted register without +7U (inner-neighbour control). Error bars show 95% block-bootstrap CI. **c**, The opposite-sign canonical (+8A, blue circles) versus wobble (+8G, orange squares) contrast relative to (C, U) shifts together to position +8 in shifted-register +7U sites across HEK293T knockouts, mouse LLC knockouts, exploratory A549 knockouts (open symbols, C cell *n* = 21 *<* 40), TCGA lung adenocarcinomas, and five cancer types outside lung adenocarcinoma pooled (*n* = 7 tumours; A *−* G = +0.231, *z* = +6.1, positive in all five types; +8A +0.139, +8G *−*0.091, *z* = *−*2.8), while straight +7U and shifted +7≠U controls stay flat at zero. **d**, Four-base skipping profile at +8 (relative to +8U) in shifted-register +7U sites mirrors the straight-register +7 profile of Fig. 2b one nucleotide downstream across human and mouse systems; dashed grey line shows the straight-register HEK293T control.

We classified every 5*^′^* splice site strictly from positions +1 to +6, comparing straight alignment against single-base pre-mRNA bulges at +4, +5, or +6 so that positions +7 and +8 were withheld completely from register assignment. Downstream of the bulge, the alignment pairs position *p* with U1 nucleotide 10 − *p* (Methods; Supplementary Note 1). In straight-register +7U sites, +8 faces U1 nucleotide 1 and +8A remained inert after CMTR2 loss (+0.021 ± 0.025 pooled across A549, HEK293T, and mouse LLC; Fig. 3b). In shifted-register +7U sites, however, +8A strongly raised exon skipping across every knockout (A549 +0.418, shifted minus straight +0.379, *z* = 3.6; cap2-null HEK293T +0.337, +0.301, *z* = 3.0; mouse LLC +0.425, +0.434, *z* = 5.1; and H3122 +0.310, *z* = 2.3), yielding a pooled shifted effect of +0.397 ± 0.049 (*z* = 8.1) and a shifted-minus-straight jump of +0.378 ± 0.055 (*z* = 6.9), closely matching straight-register +7A (Fig. 3b; Supplementary Table S5). TCGA lung adenocarcinomas replicated the jump directly in patient tumours (+0.213, *z* = 4.6). Removing the inner-neighbour pair (+7≠U) abolished the shifted +8A signal completely (−0.041 ± 0.037; shifted +7/+8 interaction +0.441 ± 0.062, *z* = 7.1; Fig. 3b).

The opposite-sign canonical-versus-wobble bifurcation shifted together to +8 across human and mouse systems (Fig. 3c,d; Supplementary Table S5). In shifted-register +7U sites, the direct A−G reversal contrast was strongly positive across cap2-null HEK293T (A − G = +0.496, *z* = +4.9; +8A +0.249, +8G −0.247), mouse LLC knockouts (A − G = +0.575, *z* = +6.3; +8A +0.333, +8G −0.242), A549 (A − G = +0.574, *z* = +5.1), TCGA lung adenocarcinomas (A − G = +0.302, *z* = +5.9; +8A +0.180, +8G −0.123), and five cancer types outside lung adenocarcinoma (BLCA, BRCA, HNSC, LUSC, and SKCM) pooled (*n* = 7 tumours; A − G = +0.231, *z* = +6.1, positive in all five types and +0.198–+0.270 under leave-one-type-out; +8A +0.139, *z* = +4.2; +8G −0.091, *z* = −2.8, negative in four of five types, with the lone exception being the exact same single-patient bladder tumour seen at +7G). Independent controls confirmed specificity: intact-versus-intact splits gave zero contrast (A − G = +0.0029, *z* = +0.59), power-matched intact sham draws rarely matched the signal (*P* = 1/122), and regression-free exact +1..+6 exon matching reproduced the full reversal (A − G = +0.249, *z* = +5.7; Supplementary Note 1).

Straight +7U and shifted +7≠U strata stayed flat (A − G = +0.017 and −0.028), and the four-base profile at +8 in shifted sites reproduced the exact V-shaped +7 fingerprint one nucleotide downstream across human and mouse cells (Fig. 3d vs Fig. 2b). A fixed-coordinate preference does not account for this one-nucleotide shift.

### Neighbouring oncogenic U1 mutations calibrate the pairing geometry one nucleotide away

To calibrate this duplex geometry independently on the immediately adjacent U1 base, we compared *CMTR2* knockouts directly against matched leukaemia lines with and without the recurrent cancer mutation U1 n.3A>C (JVM3, HG3, and MEC1 ^20^), which converts U1 nucleotide 3 from A to C and creates a strong C·G pair at intron position +6 ^20^ (Fig. 4a).

**Figure 4:**
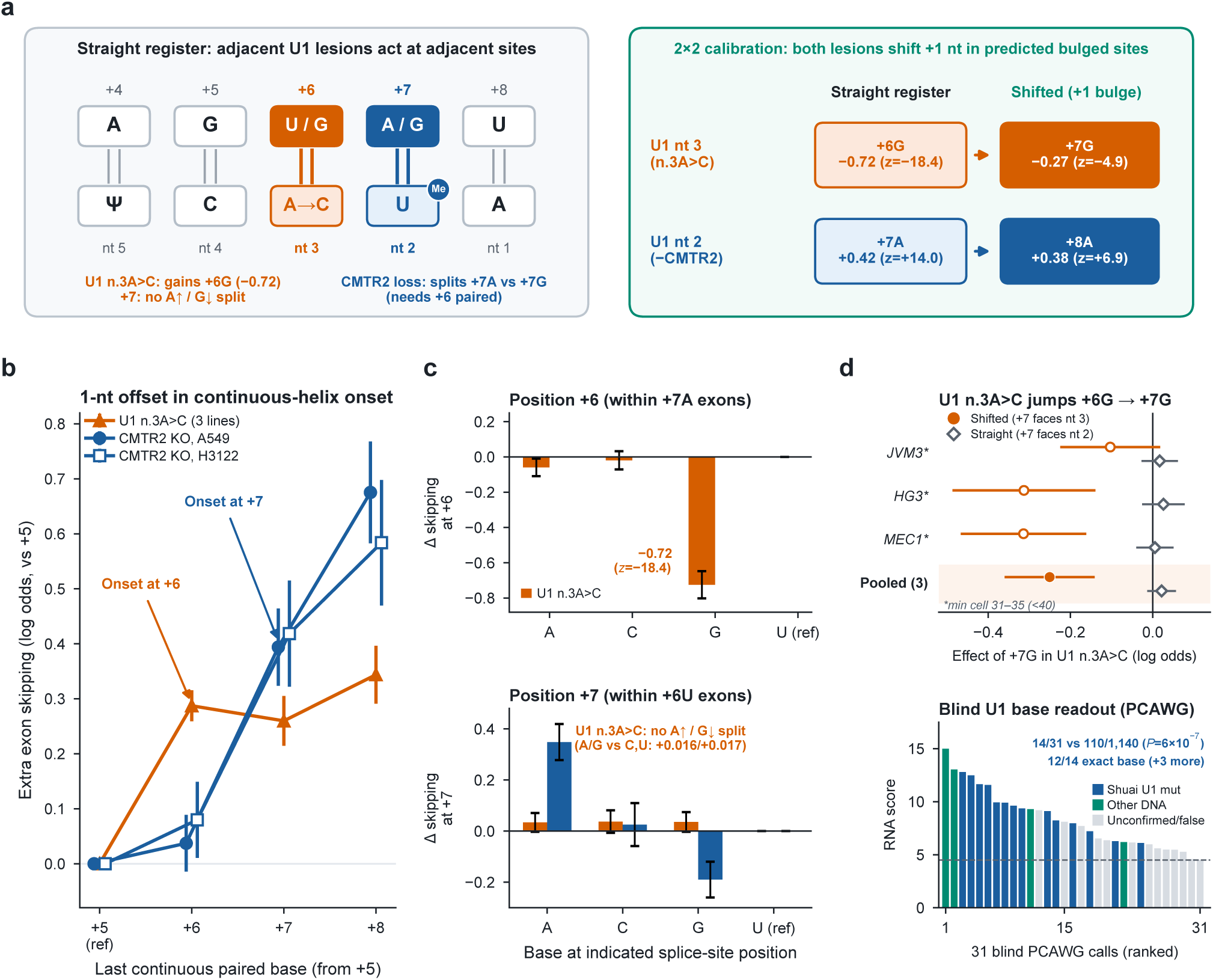
Neighbouring oncogenic U1 mutations provide independent geometric calibration one nucleotide away. **a**, Side-by-side duplex calibration (left) and 2 *×* 2 geometric grid (right) comparing oncogenic U1 n.3A>C (nucleotide 3, orange) with CMTR2 loss (nucleotide 2, blue). Both lesions act on adjacent positions (+6 vs +7) in the straight register and shift together by one nucleotide (+7G and +8A) in predicted shifted-register sites. **b**, Extra exon skipping by the terminal position of continuous pairing with wild-type U1 starting from +5 (95% CI). U1 n.3A>C steps up at +6 (+0.29), whereas CMTR2 loss in A549 and H3122 remains near zero at +6 (+0.04, +0.08) and steps up one base later at +7 (+0.39, +0.42) and +8 (+0.68, +0.58). **c**, Double dissociation by nucleotide at positions +6 (top, within +7A exons) and +7 (bottom, within +6U exons). U1 n.3A>C selectively lowers skipping for +6G (*−*0.72 vs U, *z* = *−*18.4) while showing no CMTR2-type +7A-versus-+7G split at +7 (A *−* (C, U) = +0.016, G *−* (C, U) = +0.017, *|z| <* 1), whereas CMTR2 loss splits +7A from +7G. **d**, Top: under the derived bulge classifier, U1 n.3A>C lowers skipping of +7G exons specifically in shifted-register sites (pooled three leukaemia lines: shifted *−*0.251 vs straight +0.022, difference *−*0.272, *z* = *−*4.92; individual lines shown as open symbols with minimum cell *n* = 31–35 *<* 40). Bottom: blind RNA-to-U1 base decoding across 1,224 PCAWG tumours (31 ranked patient calls; 14/31 carry a U1 mutation vs 110/1,140 uncalled unique patients in Shuai *et al.* ^20^, *P* = 6.1 *×* 10*^−^*^7^, 12/14 matching the predicted base, plus three further U1 matches and one U5 mutation in secondary DNA tables).

Stratifying exons by the terminal base of continuous pairing with wild-type U1 starting from +5 exposed a crisp one-nucleotide offset in onset (Fig. 4b). In U1 n.3A>C cells, extra exon skipping stepped up immediately at +6 (+0.29 log odds vs helices ending at +5), reflecting disruption of the wild-type A3–U+6 pair ^20,21^. In *CMTR2*-knockout A549 and H3122 cells, helices ending at +6 stayed near baseline (+0.04 and +0.08) and stepped up one nucleotide later at +7 (+0.39 and +0.42), climbing again at +8 (+0.68 and +0.58; Fig. 4b).

Four-base dissection at +6 and +7 established a clean positional separation (Fig. 4c). At +6 (within +7A exons), U1 n.3A>C strongly lowered skipping for +6G (−0.724 vs U, *z* = −18.4). Just one nucleotide downstream at +7 (within +6U exons), U1 n.3A>C produced no CMTR2-type A-versus-G bifurcation (A−(C, U) = +0.016, *z* = 0.90; G−(C, U) = +0.017, *z* = 0.94), precisely where CMTR2 loss split +7A from +7G.

In predicted shifted-register splice sites, both lesions shifted together by one nucleotide (Fig. 4a,d). When a pre-mRNA bulge at +4, +5, or +6 advances the helix, U1 nucleotide 3 shifts from +6 to +7. Under the exact same bulge classifier used for CMTR2, U1 n.3A>C’s preference for guanosine jumped from +6G to +7G: across the three leukaemia lines pooled, +7G reduced skipping by −0.251 (*z* = −4.5) in shifted-register sites versus +0.022 in straight sites (difference −0.272, *z* = −4.92, with every line pointing in the same negative direction; Supplementary Table S5). Neighbouring lesions on U1 nucleotides 3 and 2 thus trace a 2 × 2 geometric grid—acting at +6 and +7 in straight duplexes and at +7 and +8 in predicted bulged-register sites (Fig. 4a).

This pairing-geometry framework extends across the U1 5*^′^* end. Scoring 5*^′^* splice-site base gains purely from RNA across 1,224 Pan-Cancer Analysis of Whole Genomes (PCAWG) tumours ^31,32^ called 31 patients and predicted the mutated U1 nucleotide for each (Fig. 4d; Supplementary Fig. S2). In the main U1 catalogue ^20^ deduplicated to unique patients, 14 of 31 called patients carried a U1 mutation versus 110 of 1,140 uncalled patients (*P* = 6.1 × 10*^−^*^7^), and 12 of those 14 matched the exact predicted U1 base (secondary DNA tables resolve four further calls: three carry the predicted U1 base ^20,33^ and one carries U5 n.40T>G ^34^).

### Catalytic-domain mutations, enzyme specificity, and tests of alternative mechanisms

To test whether the +6/+7 rule tracks disruption of the CMTR2 catalytic domain and responds specifically to U1 nucleotide 2 modification, we integrated patient missense mutations across cohorts with over 30 genetic and metabolic perturbations (Fig. 5).

**Figure 5:**
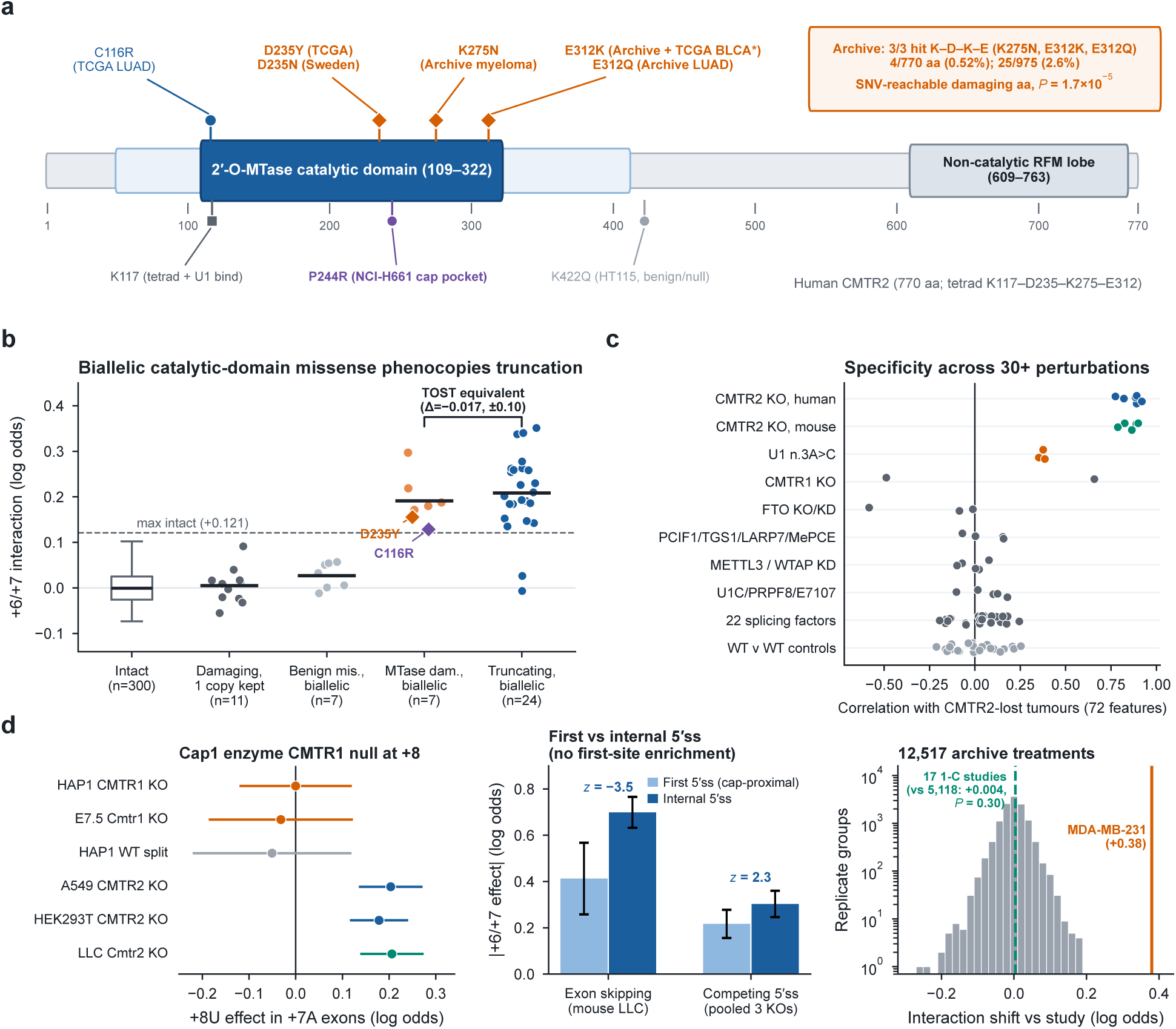
Catalytic-domain mutations, enzyme specificity, and tests of alternative mechanisms. **a**, Domain architecture of human CMTR2 (770 residues) showing the Adrift-type 2*^′^*-O-MTase catalytic domain (109–322, dark blue), N-lobe Rossmann flank (49– 412), and non-catalytic C-terminal RFM lobe (609–763). Patient missense mutations pinpointed by the splicing signature cluster at the conserved K117–D235–K275–E312 catalytic tetrad (K117/D235/K275 annotated as UniProt Q8IYT2 active site; E312 homology-inferred fourth residue of the 2*^′^*-O-MTase K–D–K–E motif; orange diamonds: archive 3/3 tetrad hits K275N, E312K, E312Q; 4 of 770 residues and 25 of 975 predicted-damaging amino-acid substitutions reachable by a single-nucleotide change, *P* = 1.7 *×* 10*^−^*^5^ under uniform sampling; TCGA D235Y and BLCA unphased candidate second hit E312K*; Swedish D235N) and cap pocket (C116R, NCI-H661 P244R), whereas linker K422Q (HT115) is benign. K117 overlaps catalytic and U1-binding roles ^15^. **b**, Patient-level +6/+7 interactions across *a priori* TCGA allele classes. Biallelic predicted-damaging missense alleles inside the catalytic domain (*n* = 7, mean +0.191, 7/7 above intact ceiling) are TOST-equivalent to biallelic truncations (*n* = 24, +0.208; Δ = *−*0.017 within *±*0.10), whereas biallelic predicted-benign missense (*n* = 7, +0.027) and retained-copy damaging alleles (*n* = 11) stay at baseline (300 held-out intact tumours shown as boxplot, 1st–99th percentile whiskers). **c**, Correlation of 72 5*^′^* splice-site features with CMTR2-lost tumours across human and mouse CMTR2 knockouts, U1 n.3A>C, CMTR1 knockouts, other cap/snRNA/m^6^A enzymes (FTO, PCIF1, TGS1, LARP7, MePCE, METTL3, WTAP), U1C/PRPF8/E7107, 22 splicing factors, and wild-type controls. **d**, Targeted mechanistic falsification tests. Left: cap1 enzyme CMTR1 knockout has zero effect at +8U in +7A exons (HAP1 0.00, mouse E7.5 *−*0.03) versus CMTR2 knockouts (+0.18 to +0.21 in plotted cell lines; +0.17 in mouse E7.5; 95% CI). Centre: cap-proximal first 5*^′^* splice sites show no enrichment over internal sites in mouse LLC exon skipping (*z* = *−*3.5), pooled competing 5*^′^* splice sites (*z* = 2.3), or intron retention (*−*0.0018). Right: histogram of 12,517 within-study replicate-group contrasts across 2,644 archive studies versus MDA-MB-231 (+0.38), with the separate study-level one-carbon metabolism check (17 studies vs 5,118 others: +0.004, *P* = 0.30) marked by dashed line.

Mapping patient missense variants onto structural classes defined *a priori* from AlphaFold ^35^ and homology modelling on CMTR1 (PDB 4N49 ^36^) revealed sharp clustering in the catalytic core (Fig. 5a; Supplementary Note 2). Across the 88,010-run human RNA archive, all three non-MDA-MB-231 missense cases called by the +6/+7 signature fell inside the conserved K117–D235–K275–E312 catalytic tetrad (4 of 770 residues, 0.52%; 25 of 975, 2.6%, of predicted-damaging substitutions reachable by a single-nucleotide change; *P* = 1.7 × 10*^−^*^5^ under uniform substitution sampling; Methods), where K117, D235, and K275 are UniProt Q8IYT2 active-site residues and E312 is the homology-inferred fourth residue of the 2*^′^*-O-MTase K–D–K–E motif ^11^: K275N (myeloma), E312K (embryonal brain tumour), and E312Q (lung adenocarcinoma). Independently, active-site D235 was mutated in TCGA head-and-neck cancer (D235Y) and Swedish lung adenocarcinoma (D235N), while exome review uncovered E312K (33% allele fraction) co-occurring (unphased) with a stop-creating deletion (C240_E246delins*, 23%) in TCGA bladder cancer TCGA-CF-A9FL-01 (interaction +0.155, score +9.0; Fig. 5a). D235N and E312Q neutralize catalytic carboxylates with minimal steric disruption, and alanine substitutions at D235 or K275 abolish cap2 catalysis *in vitro* ^11^ while retaining non-catalytic mRNA stabilization in mouse germ cells ^37^.

Across *a priori* structural classes in TCGA, biallelic predicted-damaging missense alleles inside the 2*^′^*-O-MTase catalytic domain (residues 109–322; *n* = 7) exceeded the intact ceiling in 7 of 7 tumours and reached a mean interaction of +0.191, matching biallelic truncations (+0.208; difference −0.017, 90% CI [−0.076, +0.042]; TOST equivalence within ±0.10, *P* = 0.012 and 0.001) and reproducing the four-rung helix ladder (2.16× vs 2.10×; Fig. 5b; Supplementary Table S6). By contrast, biallelic predicted-benign missense alleles (*n* = 7, mean +0.027) and retained-copy damaging alleles (*n* = 11, +0.005) stayed at baseline. In the unbiased Swedish lung cohort, active-site D235N reached 0.90× of a truncation (rank 2/198), whereas damaging non-catalytic K80E (18.5 Å away) scored −0.04× (rank 127/198). Because K117, whose K117N substitution disrupts U1 co-immunoprecipitation ^15^, sits inside the catalytic tetrad itself, public alleles establish the necessity of an intact 2*^′^*-O-MTase catalytic domain and motivate matched catalytic-dead rescue assays to resolve catalysis from domain folding or U1 interaction (Supplementary Note 2).

Direct perturbation comparisons established strong enzyme and substrate specificity (Fig. 5c,d). Across 72 5*^′^* splice-site features, human and mouse *CMTR2* knockouts tightly mirrored CMTR2-lost tumours (*r* = 0.77–0.92), whereas 22 splicing-factor knockdowns (*r* = 0.02 ± 0.13), U1 snRNP and core-spliceosome perturbations (U1C, PRPF8, PRPF38A, SF3B1; *r* ≤ 0.18), and RNA-modification enzymes (METTL3, WTAP, PCIF1 ^38^, TGS1, LARP7, MePCE, FTO ^39^; *r* ≤ 0.16) did not (Fig. 5c). Knocking out the cap1 enzyme *CMTR1*, which methylates U1 nucleotide 1 opposite +8 ^22^, yielded no analogous rule at +8U within +7A exons (0.00 in HAP1; −0.03 in mouse E7.5 embryos vs +0.17–+0.21 across all five human and mouse *CMTR2* knockouts; HAP1 *CMTR1* knockout shared part of the CMTR2 profile, including +7A at +0.262 (*z* = 6.2; *r* = 0.66), whereas mouse *Cmtr1*-null embryos did not (*r* = −0.49), and neither moved the rule to +8; Fig. 5c,d). Likewise, cap-proximal first 5*^′^* splice sites showed no enrichment over internal splice sites: the primary intron-retention contrast was −0.0018 (95% CI [−0.0098, +0.0063]), while first-site +6/+7 shifts were smaller than internal sites in mouse LLC exon skipping (+0.41 vs +0.70, *z* = −3.5) and pooled competing 5*^′^* splice sites (−0.22 vs −0.30, *z* = 2.3; Fig. 5d). Finally, 17 one-carbon metabolism studies (*MTAP* loss, PRMT5/MAT2A inhibition, methionine restriction) matched the remaining 5,118 archive studies (+0.004, *P* = 0.30), and across 12,517 within-study replicate-group contrasts in 2,644 studies, no chemical or physiological treatment approached genetic CMTR2 loss (Fig. 5d).

### Recessive biallelic loss across human tumours, cancer cell lines, and the proteome

Applying the +6/+7 rule across patient and cell-line cohorts revealed that CMTR2 behaves predominantly as a recessive biallelic lesion (Fig. 6a). In TCGA, biallelic truncations (*n* = 24) achieved a median single-tumour *z* score of 8.38 (patient-level interaction +0.208; 22/24 above 180 held-out intact controls, *P* = 2 × 10*^−^*^11^), whereas single-copy deletions (median *z* = 0.01 across 1,745 pan-cancer tumours; interaction +0.010 across 157 tumours in the nine truncation-bearing cancer types; Fig. 6a) and retained-copy truncations (*n* = 15, median *z* = 0.93, interaction +0.057) stayed near baseline. Among non-LUAD tumours carrying truncations, loss of the remaining copy increased the splicing shift across the pooled cohort (7 biallelic across five cancer types vs 15 retained-copy: raw Δ = +0.117, exact one-sided permutation *P* = 0.0087; cancer-type-centred +0.110, *P* = 0.0102; within the three cancer types containing both classes, +0.091, *P* = 0.167; Methods), and one of only two elevated retained-copy tumours carried the co-occurring, unphased E312K variant (Fig. 6a). Pure DNA-genotyped CCLE cancer cell lines (*n* = 1,009 RNA runs), free from tumour-purity variation, cleanly separated all three homozygous truncation lines (MDA-MB-231 +0.301, NCI-H1915 +0.298, NCI-H1373 +0.255) from all four heterozygous truncation lines (−0.017 to +0.052; exact permutation *P* = 0.0286, all sitting inside the 381-line wild-type range −0.082 to +0.077), alongside homozygous cap-pocket P244R (NCI-H661, +0.175) versus benign linker K422Q (HT115, +0.013; Fig. 6a).

**Figure 6:**
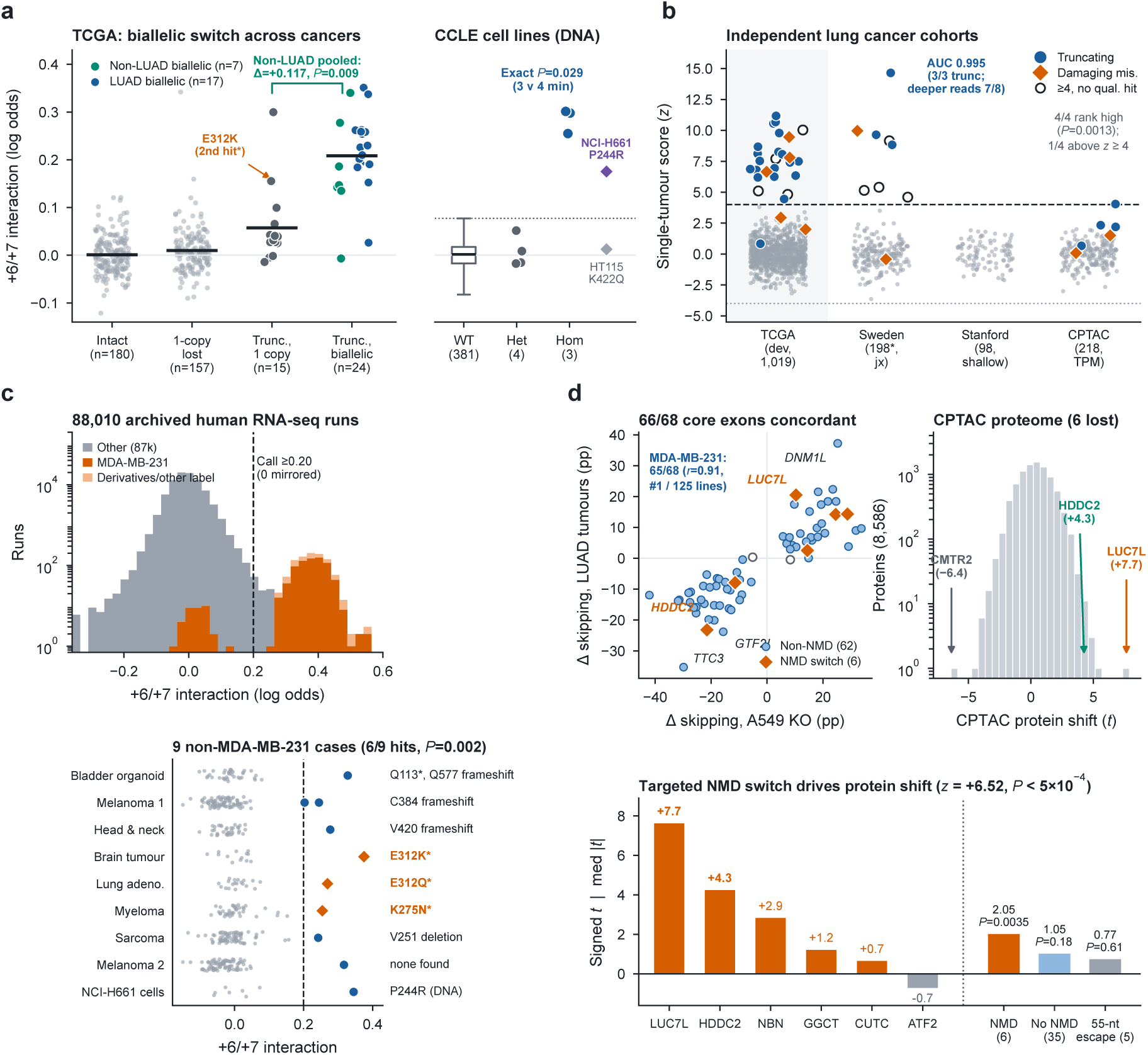
Recessive biallelic CMTR2 loss across human tumours, cancer cell lines, an 88,010-run archive, and the proteome. **a**, Left: TCGA patient-level +6/+7 interactions across zygosity classes. Among non-LUAD tumours with truncations, loss of the remaining copy (teal, *n* = 7) is associated with a larger splicing shift than retained-copy truncations (dark grey, *n* = 15) in the pooled analysis (raw Δ = +0.117, exact one-sided permutation *P* = 0.0087; cancer-type-centred +0.110, *P* = 0.0102; three cancer types contain both classes; Methods); one of two elevated retained-copy tumours carries the unphased BLCA E312K candidate second hit (orange arrow). Right: DNA-defined CCLE cell lines completely separate 3 homozygous truncations (blue) from 4 heterozygous truncations (exact *P* = 0.029, all inside 381 wild-type lines), plus NCI-H661 (P244R) versus HT115 (K422Q). **b**, Single-tumour score (*z*, threshold *≥* 4 dashed) in TCGA development and three independent lung cohorts: Sweden (*n* = 198 evaluable at uniform 16M depth, 3/3 truncations at ranks 1, 3, 5, AUC 0.995; deeper reads, up to 40M spots, 7/8 called vs 0/16 matched), Stanford (shallow reads), and CPTAC (218 transcript-level tumours, 4/4 truncations rank high, *P* = 0.0013, and 1/4 exceeds the fixed threshold); zero mirrored calls across all cohorts. **c**, Top: +6/+7 interaction across 88,010 human RNA-seq runs highlighting labelled MDA-MB-231 (636/707 runs called across 94 held-out studies; *≥* 1 called run in 88), metastatic derivatives and unlabelled MDA-MB-231 swaps (101/107 derivatives across 13 studies), and zero mirrored calls. Bottom: nine non-MDA-MB-231 called cases (6/9 qualifying CMTR2 hits, *P* = 0.002; catalytic tetrad hits in orange diamonds) versus uncalled samples from the same studies (grey). **d**, Exon-to-proteome propagation. Top left: 66/68 core exons shift concordantly between A549 knockouts and TCGA LUAD (and 65/68 in MDA-MB-231, *r* = +0.91, #1/125 lines); six NMD-switch exons shown as orange diamonds. Top right: CPTAC protein shifts across 8,586 proteins highlighting CMTR2 (*−*6.4), HDDC2 (#10, +4.3), and LUC7L (#1, +7.7). Bottom: signed CPTAC protein shifts of the six NMD-switch exons (signed combined *z* = +6.52, permutation *P <* 5 *×* 10*^−^*^4^; remaining five genes after removing *LUC7L*, post-hoc *P ≈* 0.0015) alongside unsigned median *|t|* for NMD targets (2.05, matched-gene permutation *P* = 0.0035) versus non-NMD coding targets (1.05, *P* = 0.18) and 55-nt NMD-escape PTC negative controls (0.77, *P* = 0.61).

Fixed on TCGA lung cancers (*z* ≥ 4, catching 16/17 biallelic LUADs and 0/483 intact), the single-tumour score generalized to independent lung cohorts with zero mirrored or wrong-position control calls (Fig. 6b). Among 198 evaluable Swedish lung cancers ^40^ subsampled to 16 million spots, all three truncations ranked 1, 3, and 5 (AUC 0.995; exact enumeration *P* = 5.5 × 10*^−^*^6^); deeper reads (up to 40 million spots) recovered qualifying *CMTR2* mutations in 7 of 8 called tumours versus 0 of 16 matched controls (Fisher exact *P* = 2.3 × 10*^−^*^5^), including catalytic D235N. In 218 transcript-level CPTAC lung cancers ^41,42^ (median purity ∼ 0.35), all four truncations ranked high (*P* = 0.0013), and the one tumour above the fixed TCGA threshold was truncated, while shallow Stanford reads ^43^ remained below threshold (Fig. 6b; full contingency tables in Supplementary Table S8). A ten-exon targeted panel chosen in knockouts and lung adenocarcinomas replicated detection in other cancer types (5 of 7 biallelic truncations above *z* = 4 versus 14 of 4,776 intact tumours) and ranked the three Swedish truncations 2nd, 3rd, and 4th of 198 (exact *P* = 5.5× 10*^−^*^6^; Supplementary Table S7). By contrast, CMTR2 loss and the RBM39 degrader indisulam acted on orthogonal exon sets (*r* = 0.004 vs RBM39 knockdown #1 at *r* = 0.14) and indisulam left the +6/+7 interaction intact (+0.46 vs +0.45; Supplementary Fig. S1).

Scanning 88,010 human RNA-seq runs (5,760 scoreable studies across 6,939 recount3 study files ^44^; zero mirrored or +8 control calls in 71,887 held-out runs) confirmed and broadly extended the reported CMTR2 deficiency of MDA-MB-231 ^15,17^, the workhorse triple-negative breast cancer model (homozygous frameshift C427Lfs*2 at 0.95 allele fraction ^45^, depleted protein ^46^; Fig. 6c). Across 94 held-out studies from independent laboratories, the signature recurred in 636 of 707 MDA-MB-231 runs (≥ 1 called run in 88 of 94 studies), versus 2 of 13,603 runs from the 105 other cell lines with ≥ 20 runs (3 of 15,820 across all 532 other labelled lines, the third being P244R-homozygous NCI-H661). RNA genotyping proved both unexpected hits (labelled BT-474) were MDA-MB-231 swaps, while five genotyped studies of uncalled “MDA-MB-231” runs carried non-MDA-MB-231 genotypes (Supplementary Fig. S2). Metastatic MDA-MB-231 derivatives (LM2, 1833, BrM2) replicated the signature across 13 studies (101/107 runs, median +0.38), whereas unrelated triple-negative lines remained flat (−0.001). Beyond this shared genotype, nine independent archive cases yielded qualifying *CMTR2* variants in 6 of 9 versus 1 of 18 depth-matched controls (*P* = 0.002), including the three K–D–K–E hits (Fig. 6c).

Finally, we traced the reproducible CMTR2-regulated cassette exons to the human tumour proteome (Fig. 6d). Of 68 core exons altered in both A549 and H3122 knockouts, 66 shifted concordantly in CMTR2-lost LUADs and 65 in MDA-MB-231 (*r* = +0.91, rank #1 of 125 archive lines, *P* = 0.008; Supplementary Fig. S2). Explicit MANE translation showed that coding targets preferentially preserve reading frame (76.2% in-frame vs 55.9% background, *P* = 0.011; with 5*^′^* untranslated region enrichment at 18/68 vs 203/2,461, OR = 4.00, exact Fisher *P* = 1.1 × 10*^−^*^5^), indicating that CMTR2 loss primarily rewrites protein isoforms rather than global protein abundance. Six core exons, however, create or remove premature termination codons predicted by the 55-nucleotide rule to trigger nonsense-mediated decay (NMD), and these six switches drove a strong directional protein shift in CPTAC tumours (signed combined *z* = +6.52, permutation *P <* 5 × 10*^−^*^4^; unsigned median |*t*| = 2.05, matched-gene permutation *P* = 0.0035; remaining significant across the other five NMD-switch genes after removing *LUC7L*, *P* ≈ 0.0015; Fig. 6d; Supplementary Table S7). The top-shifting protein among all 8,586 quantified human proteins was the U1-associated factor LUC7L (*t* = +7.65, family-wise *P <* 5 × 10*^−^*^4^), whose predicted 70-nt poison exon skipped 20.5 percentage points more often in CMTR2-lost tumours (and nearly completely in MDA-MB-231), with LUC7L protein elevated across tumours and homozygous-null cell lines (combined *z* = +2.46). The mouse counterpart of this exon responds to loss of the U1-associated factor PRPF40A ^47^, and LUC7 paralogues partition 5*^′^* splice-site classes ^48^, placing CMTR2 upstream of a poison-exon circuit within the U1 machinery itself. Next came HDDC2 (#10 of 8,586, *t* = +4.27). By contrast, both 35 non-NMD coding targets (*P* = 0.175) and five PTC exons escaping NMD by the 55-nt rule (*P* = 0.61) remained flat (Fig. 6d).

## Discussion

Our results reveal how a single conserved chemical mark at the 5*^′^* tip of U1 snRNA shapes mammalian splice-site choice. Rather than scaling splice-site affinity uniformly, the response to CMTR2 loss follows the fine base-pairing geometry of the U1–5*^′^* splice-site duplex: canonical Watson–Crick A·U pairs opposite cap2-methylated U1 nucleotide 2 become prone to exon skipping, whereas wobble G·U pairs move in the opposite direction; the rule requires an unbroken helix through +6 and amplifies 1.82–2.07-fold in log odds across knockouts when pairing extends to +8; and both canonical and wobble effects shift together from +7 to +8, as predicted for an alternative pairing register, alongside a parallel +6G-to-+7G shift for mutations at neighbouring U1 nucleotide 3. Together, these findings establish a model in which CMTR2 loss alters recognition at the normally cap2-modified second nucleotide of U1 ^11,12^ in a manner governed by local pairing geometry rather than baseline duplex strength, extending the principle established for U1 pseudouridine Ψ5 ^7^.

The energetics and polarity align with RNA duplex biophysics. In a two-state approximation, an interaction of 0.38–0.49 log odds corresponds to ∼ 0.23–0.30 kcal mol*^−^*^1^ at 37 *^◦^*C, of the same order as typical 2*^′^*-O-methyl stabilization energies in model RNA duplexes ^49^. Because 2*^′^*-O-methylation biases the ribose toward the C3*^′^*-endo conformation ^28,29^, losing it would selectively destabilize linear Watson–Crick A·U pairs at the fraying helix terminus while relieving steric constraint on G·U wobble pairs—a sign reversal that would explain why monotonic 11-nucleotide strength scores such as HBond and nearest-neighbour Δ*G* ^25^ capture *<* 1% of reproducible splicing covariance. The four-rung continuous-helix ladder is consistent with terminal stacking cooperativity, while the opposing polarity at +5 and exon-side positions invites interplay with U1-associated LUC7 paralogues, which partition the same 5*^′^* splice-site classes ^48,50,51^ and include LUC7L, the #1 upregulated protein upon CMTR2 loss. Elevated LUC7L could therefore both remodel the proteome and feed back on 5*^′^* splice-site choice, a circuit now open to targeted exon and expression interventions.

Structural and experimental studies can now build directly on these findings. Visualizing cap2- versus cap1-modified U1 snRNP bound to straight and bulged +7A and +7G substrates, paired with matched catalytic-dead rescue assays that also monitor U1 snRNP association ^15^ and with splice-site reporters tested against compensatory U1, will separate ribose methylation from CMTR2–U1 protein interactions and resolve how trans-acting factors shape the +5 polarity. These foundations are timely as CMTR2 enters clinical translation along two distinct axes: exploiting chronic CMTR2 deficiency with RBM39 degraders or immunotherapy ^15,52^, where the orthogonal exon targeting of indisulam points to cumulative missplicing burden rather than shared targets, and acute pharmacological targeting of CMTR2, exemplified by the liposomal CMTR2 inhibitor AT-1965, which triggers immune-mediated tumour regression preclinically ^53^ and is in Phase 1/2 evaluation (ClinicalTrials.gov NCT06234098). Prospective cohorts with matched DNA, deep junction coverage, and tumour purity will define how this candidate RNA readout, which distinguishes biallelic inactivation from the more than one-third of truncating carriers (15 of 39) that retain a second copy with minimal splicing shift, can guide treatment selection.

Beyond lung cancer, two broader implications stand out. Practically, confirming across 88 of 94 held-out studies and widely used metastatic derivatives that the reported CMTR2 deficiency of MDA-MB-231 ^15,17^ carries this conserved splicing signature, while exposing mislabelled cell-line swaps, provides an immediate, deeply profiled benchmark for RNA biology and alerts cancer researchers that splicing and proteomic phenotypes in MDA-MB-231 can reflect CMTR2 deficiency. Conceptually, an enzyme modifying a single terminal nucleotide of an essential RNA machine writes a sharp, register-tracking substrate rule rather than silencing the machine ^54–57^. Because snRNA genes are repetitive and largely invisible to exome sequencing ^20,21,58^, reading pairing-geometry signatures directly from tumour RNA opens a general path to uncover hidden noncoding lesions of the spliceosome.

## Methods

### Public datasets and read processing

All analyses used publicly available datasets (Supplementary Table S1). TCGA splice-junction counts (7,733 tumours across 18 cancer types), Swedish (GSE81089, *n* = 199 ^40^) and Stanford (GSE103584, *n* = 98 ^43^) lung cohorts, and 6,939 human RNA-sequencing study files (5,760 scoreable studies, 88,010 usable runs) were obtained through recount3 ^44^. TCGA somatic calls came from MC3 ^59^ and allele-specific copy number from pan-cancer ABSOLUTE ^60^. Isogenic knockout RNA-seq datasets comprised A549 (3 clones), NCI-H3122 (2 clones), mouse LLC (3 clones), and indisulam-treated A549 (PRJDB18501 ^15^); chemically confirmed cap2-null HEK293T *CMTR2* knockouts (GSE196043 ^12^); *Cmtr2*-null mouse E8.5/E9.5 embryos and yolk sacs (GSE271281 ^18^); E7.5 *Cmtr2*- and *Cmtr1*-null embryos and HAP1 *CMTR1* knockouts (GSE235348 ^19^); U1 n.3A>C leukaemia lines (GSE134197 ^20^); 22 splicing-factor knockdowns (GSE52834); METTL3/WTAP knockdowns (GSE50582 ^61^); the additional enzyme and splicing-factor perturbations of Fig. 5c, covering METTL3 and WTAP ^62,63^, FTO ^64–66^, PCIF1, LARP7 ^55^, TGS1 ^67^, MePCE ^68^, U1C ^69^, U1 antisense block ^70^, and PRPF8, PRPF38A, and the SF3B inhibitor E7107 ^71^ (accessions in Supplementary Table S1); and CPTAC lung cohorts ^41,42^. For raw FASTQ knockout libraries, reads were matched exactly on both strands against unique 30-nt junction sequences (15 nt per exon) covering TCGA lung events and GENCODE v46 basic introns ^72^ (or mm39 UCSC knownGene for mouse), subsampling up to 30 million evenly spaced spots per run where needed.

### Pan-cancer splice-site preference modelling and discovery split

For each tumour and event class (skipped exons, competing 5*^′^* and 3*^′^* splice sites, retained introns), deviations in splice-site usage relative to cancer-type baselines were regressed via ridge regression ^73^ on sequence-only features (−3 to −1 and +3 to +8 of the 5*^′^* splice site, 3*^′^* splice site, polypyrimidine tract, branch-point window, short motifs, and lengths), fitting odd and even chromosomes separately and scaling coefficients to within-cancer-type robust *z* scores. Patients were deterministically partitioned into Half A (*n* = 3,767) and Half B (*n* = 3,966); the calling rule (combined score *>* 6, competing 5*^′^* splice sites and skipped exons each *>* 1.5, mirrored control reversed) was fixed on Half A and tested once on Half B. Enrichment of truncating carriers among called Half B tumours used a one-sided Fisher exact test on the 3,717 tumours with exomes (Supplementary Table S8). A second, burden-weighted Poisson test took as the expected count the sum, over called tumours, of the probability of carrying a truncation given the 39 *CMTR2* carriers cohort-wide and each tumour’s share of all truncating mutations (14 observed, 0.20 expected; nominal *P* = 1.2 × 10*^−^*^21^). The preference profile in Figs. 1b and 5c averages the 25 truncated tumours with a raised signature score; the 24 tumours with DNA-defined biallelic truncation give the same profile (*r* = 0.999 across 72 features).

### Conditional +6/+7 interaction, four-base polarity, and continuous-helix models

For every exon with ≥ 20 junction reads in both conditions, the change in log odds of skipping was regressed on all sequence features weighted by inverse counting plus between-exon variance. In the +6/+7 pairing model, individual +6 and +7 base terms were replaced by indicators for +6U, +7A given +6U, and +7A given +6 not U, defining the +6/+7 interaction as the difference between the latter two terms. Standard errors came from 200 block-bootstrap resamples across 250-kb genomic blocks; the resulting *z* scores measure locus-level precision across exons, with biological replication shown by individual clones, patients, and cohorts (Supplementary Table S2). TCGA groups in this analysis were defined by DNA alone: truncation with no remaining intact copy versus no *CMTR2* mutation with both alleles present. The tumour comparisons in Figs. 2b, 2d, and 3b–d used the same truncated tumours against controls with no *CMTR2* mutation and a signature score between −1 and +1; controls defined by DNA alone gave matching lung adenocarcinoma estimates (+7A +0.210 versus +0.211; +7G −0.108 versus −0.111; +6U/+8U rung +0.352 versus +0.348; shifted-register +8 A − G +0.304 versus +0.302). Sensitivity re-analyses in A549 and H3122 confirmed that the +6/+7 interaction persisted without the minimum skipping-read filter, within every read-coverage tertile, after down-sampling knockout depth to match controls, and under a pseudocount-free stratified Mantel–Haenszel estimator. For four-base comparisons at +7 (given +6U) or +6 (given +7A), indicators for A, C, and G were estimated relative to U. For continuous-helix length (Fig. 4b), splice sites were stratified by the last position of continuous canonical pairing with wild-type U1 starting from +5 (+5, +6, +7, or +8). For the four-rung flanking ladder (Fig. 2d), exons with +7A were stratified into +6U & +8U, +6U only, +8U only, and neither, relative to non-+7A exons in the same stratum, and pooled across knockouts by inverse-variance weighting.

### Head-to-head splice-site strength score benchmark

Across exons measured in A549, H3122, and HEK293T knockouts with clean 11-nt (−3 to +8) sequences, reproducible skipping variation was defined as cross-line covariance. For a model trained in line *a* on one chromosomal half and predicting *p* in line *b* on the other half, the share was *c*|*c*|/[Var(*p*) Cov(*y_a_, y_b_*)] with *c* = Cov(*p, y_b_*), weighted by measurement precision and averaged across the four train/test splits; negative values mark predictions in the opposite direction. The signed held-out squared correlation *r*^2^, *c*|*c*|/[Var(*p*) Var(*y_b_*)], is listed beside it in Supplementary Table S3; because measured changes correlate at *r* = 0.365 between A549 and H3122, N12 and the full model reach *r*^2^ = 6.2% and 12.9% versus 0.9% for PWM9. Seven additive strength metrics were benchmarked: the official 262,144-entry 11-nt HBond lookup table (`spliceSites` v1.31.0 ^25^), a rule-based HBond implementation, an empirical pair-tier sum (GC=3, AU=2, GU=1; sensitivity check with GU=2 gave −0.5% to −0.4%), fixed- and free-register Turner-2004 nearest-neighbour Δ*G* ^27^ (ViennaRNA v2.7.2 ^74^), a 9-nucleotide −3 to +6 log-odds weight matrix (PWM9), and the MaxEntScan 5*^′^* model over the same window ^24^. Per-position pairing effects (−3 to +8) were estimated jointly and calibrated against 2,000 circular genome rotations (null *z* s.d. = 1.01). Monotone additive pair-tier models were fitted by constraining all 14 step coefficients (or 10 steps when GU=2) to a single sign.

### Derived shifted-register alignment and wobble shift tests

Each 5*^′^* splice site was classified using positions +1 to +6 only against U1 nucleotides 1–11 (AUACUUACCUG, counting Ψ as U and allowing A·U, G·C, and G·U pairs). Canonical pairing counts matched position *p* to U1 nucleotide 9 − *p*. For a 1-nt pre-mRNA bulge at *k* ∈ {4, 5, 6}, upstream positions (*p < k*) paired with 9 − *p* and downstream positions (*p > k*) shifted by one nucleotide to pair with U1 nucleotide 10 − *p*, so that intron +7 faces U1 nucleotide 3 and intron +8 faces cap2-methylated U1 nucleotide 2. This alignment-derived mapping replaced an initial index (8 − *p*) and is used for every register result in the paper. A site was called shifted when the best bulged alignment gained at least one base pair over straight alignment (Supplementary Note 1 compares both classifiers and lists which contrasts had been examined earlier). For CMTR2 +8A and four-base (+8A/C/G/U) tests, +7 and +8 sequence covariates were held out and eight (or sixteen) register × +7U × +8-base cells were fitted; datasets required a minimum cell count of 40 exons to be declared testable. For U1 n.3A>C, +6, +7, and +8 covariates were held out and cells tested +7G across shifted versus straight registers. Calibration of shifted-wobble *z* scores was verified using 400 circular genome rotations.

### Patient-level biallelic switch, CCLE lines, and allelic equivalence

Patient-level interactions were estimated without regression on DNA-defined TCGA groups by taking each exon’s log-odds skipping deviation from cancer-type intact medians (holding out 20 intact tumours per cancer type: 180 across nine truncation-bearing cancer types for Fig. 6a and 300 across 15 cancer types for Fig. 5b) and averaging (+7A minus non-+7A) across 16 strata defined by −1G, +3A, +4A, and +5G. Non-LUAD biallelic (*n* = 7) versus retained-copy (*n* = 15) tumours were compared via exact exhaustive exchangeability permutation across all 170,544 labellings (raw Δ = +0.117, *P* = 0.0087; cancer-type-centred +0.110, *P* = 0.0102; within-cancer-type-only sensitivity across the three types containing both arms, 4 vs 6, +0.091, *P* = 0.167). In CCLE (*n* = 1,009 RNA runs mapped to DepMap models), genotypes were called strictly from DNA variant allele fractions (≥ 0.85 homozygous) and absolute copy number, inspecting both `VariantInfo` and `MolecularConsequence`; homozygous (*n* = 3) vs heterozygous (*n* = 4) truncations were tested by exact exhaustive permutation (minimum *P* = 1/35 = 0.0286). For allelic equivalence, CMTR2 residues were partitioned *a priori* using homology modelling on PDB 4N49 ^36^ and AlphaFold AF-Q8IYT2-F1 v6 ^35,75^ into K117, active-site D235/K275/E312, SAM/cap pocket (39 residues), remaining 2*^′^*-O-MTase domain (109–322), non-catalytic C-terminal Rossmann lobe (609–763), and linker/tails, applying AlphaMissense ≥ 0.564 ^76^ and two one-sided equivalence tests (TOST) at equivalence bound Δ = 0.10 log odds. For the exploratory tetrad enrichment, the denominator was the 975 AlphaMissense-damaging amino-acid substitutions reachable by a single-nucleotide change in the *CMTR2* coding sequence, 25 of which fall on K117, D235, K275, or E312 (three of three archive hits, (25/975)^3^ = 1.7 × 10*^−^*^5^ under uniform sampling; 29 of 1,153 when nucleotide paths are counted separately, *P* = 1.6 × 10*^−^*^5^); restricting the set to the UniProt-annotated K117, D235, and K275 leaves one of three hits (*P* = 0.057).

### Independent lung cohorts, 88,010-run RNA archive, and proteomics

Single-tumour scores expressed each sample’s +6/+7 interaction as a within-cohort robust *z* score (threshold *z* ≥ 4 fixed on TCGA lung cancers; minimum 2.5 million junction reads), paired with mirrored (−4), +8U, and preceding-exon negative controls. Because *CMTR2*’s coding sequence resides in its terminal exon, variants in Swedish and archive RNA reads were called directly from exon reads (excluded from the splicing score; truncations ≥ 3 reads, ≥ 10%, depth ≥ 8; damaging missense ≥ 20%, AlphaMissense ≥ 0.564, excluding recurrent artefacts). In the 6,939-study recount3 archive, a sample was called when the interaction was ≥ 0.20 overall and ≥ 0.10 (*z* ≥ 3) on odd and even chromosomes separately; the comparison with 105 other cell lines uses labelled lines without known *CMTR2* loss and with ≥ 20 held-out runs, and counts for all 532 other labelled lines are given in Supplementary Table S8; sample identities were verified via homozygous mismatches across common 1000 Genomes exonic variants ^77^. For the 68 core exons (changing in both A549 and H3122 KOs), reading frames and NMD predictions (PTC *>* 55 nt upstream of the last exon–exon junction) were derived by explicit translation of GENCODE v46 MANE transcripts. The human *LUC7L* exon (chr16:228,333–228,402, hg38) and its mouse counterpart (chr17:26,472,948–26,473,018, mm39) are identical apart from a single inserted base in mouse (70 versus 71 nt) and share the same 5*^′^* splice site (GCC|GUGAGUCA). Whole-protein abundances in six CMTR2-lost CPTAC tumours ^41,42^ (8,586 proteins) and CCLE proteomes ^46,78^ were evaluated without imputation using tumour-label and abundance/missingness/essentiality-matched gene permutations (2,000 draws).

## Data availability

All datasets analysed here are public under the accessions in Supplementary Table S1; no new data were generated.

## Code availability

Analysis code is provided as Supplementary Code (`supplementarycode.zip`). Its `verify.py` recomputes this paper’s central knockout results, without any download or reference genome, and prints them beside the reported values. The archive includes the event table, the junction panel, junction counts for the 29 knockout and control sequencing runs, and the splice-site sequence windows, so the sequences and pairing-register assignments behind these results can be re-derived independently. Inputs too large to attach are named with their accessions in the archive’s README.

## Acknowledgements

This work was supported by the National Institutes of Health (R01HG014004). We thank the patients and investigators who made TCGA, CPTAC, PCAWG, DepMap/CCLE, recount3, and the public knockout datasets openly available.

## Author contributions

H.C. and S.S. conceived the study, designed the analyses, interpreted the results, and wrote the manuscript.

## Supplementary Information

**Contents:** Supplementary Notes 1–2; Supplementary Figures S1–S2; Supplementary Tables S1–S8.

## Supplementary Note 1. Register classifier and shifted-register wobble reversal

Bulging a pre-mRNA nucleotide advances every subsequent intronic position by one base relative to U1 snRNA, so downstream positions (*p > k*, for bulge *k* ∈ {4, 5, 6}) pair with U1 nucleotide 10 − *p*. This alignment-derived mapping, which replaced an initial index (8 − *p*) after the first register analysis, places intron position +7 opposite U1 nucleotide 3 and intron position +8 opposite cap2-methylated U1 nucleotide 2. Across 25,452 annotated human skipped-exon 5*^′^* splice sites, the two classifiers agreed on 92.0% of sites overall (Jaccard 0.471 on shifted calls: 2,429 derived vs 3,245 initial, 1,816 shared). The alignment-derived classifier sharpened every geometric contrast: (i) the CMTR2 +8A shifted-minus-straight jump increased from +0.251 to +0.379 in A549, +0.220 to +0.301 in HEK293T, +0.205 to +0.434 in mouse LLC, and +0.120 to +0.213 in TCGA LUAD (three-knockout pool +0.378 ± 0.055, *z* = 6.9; H3122, with a minimum cell of 37 exons against the 40-exon criterion, is shown separately and agrees in sign and size); (ii) the U1 n.3A>C +7G shifted-minus-straight jump in pooled leukaemia lines sharpened from −0.188 (*z* = −3.6) to −0.272 (*z* = −4.92, minimum cell *n* = 54; individual lines, with minimum cells of 31–35, all agree in sign); and (iii) four-base analysis at +8 under the derived classifier revealed that wobble +8G also reverses sign cleanly at +8 across HEK293T knockouts (−0.247, *z* = −3.2), mouse LLC knockouts (−0.242, *z* = −2.6; A − G = +0.575, *z* = +6.3; exploratory mouse embryos pooled A − G = +0.372, *z* = +3.9), TCGA LUAD (−0.123, *z* = −3.3), and five non-LUAD cancer types pooled (−0.091, *z* = −2.8; A − G = +0.231, *z* = +6.1; Supplementary Table S5). Both the initial and the alignment-derived classifier satisfy all five shifted-wobble contrasts on the same seven-patient pool (+8A positive, +8G negative, A − G positive, shifted minus straight positive, and +7U versus +7 ≠ U in the predicted direction). The +8G response and its conditional contrasts are new predictions of the geometry; +8A had been examined with the initial index in knockouts and LUAD, and the five non-LUAD cohorts had contributed to the straight-register +7 analyses. All robustness checks use the alignment-derived classifier throughout: leave-one-cancer-out A − G stays +0.198–+0.270 (dropping SKCM leaves G − (C, U) negative at *z* = −1.72), per-type A − G is positive in 5/5 types and G − (C, U) negative in 4/5 (single-patient BLCA +0.068), 400 circular genome rotations give null *z* s.d. = 0.92–1.04, intact-versus-intact splits give +8A = +0.0021, +8G = −0.0009, and A − G = +0.0029 (*z* = +0.59), regression-free weighted means with exact +1..+6 exon matching give G − (C, U) = −0.086 (*z* = −2.15) and A − G = +0.249 (*z* = +5.73), and odd/even chromosome splitting keeps A − G balanced (+0.214 vs +0.224) while G − (C, U) alone is stronger on even than odd chromosomes (−0.122 vs −0.036). The +8G response depends on the inner neighbour as predicted (+7U − +7 ≠ U) in TCGA LUAD (−0.168, *z* = −3.9), mouse LLC (−0.310, *z* = −2.8), and the five non-LUAD cancer types pooled (−0.090, *z* = −2.3). Excluding G·U wobble pairs from the +1..+6 register classifier collapsed even the positive-control +8A shift (+0.001), confirming that shifted-register splice sites rely on G·U pairing to form bulged duplexes.

## Supplementary Note 2. Structural dissection of CMTR2 missense alleles

To test whether loss of methyltransferase catalysis can be separated from non-catalytic U1-protein interactions in public cohorts, we partitioned all 770 CMTR2 residues *a priori* using homology alignment onto SAM/RNA-bound CMTR1 (PDB 4N49) and AlphaFold AF-Q8IYT2-F1 v6 into: K117 (UniProt Q8IYT2 active site and the sole residue with published U1-protein binding disruption, K117N), active-site D235/K275 plus homology-inferred fourth 2*^′^*-O-MTase K–D–K–E tetrad residue E312, SAM/cap pocket (39 residues, including P244 at 2.4 Å from capped RNA and C116 at 1.34 Å from K117), remaining 2*^′^*-O-MTase domain (109–322), non-catalytic C-terminal RFM lobe (609–763), and linker/tails (including benign K422Q in HT115, 23 Å from the catalytic set, conservation 0.56). Two structural conclusions follow. First, no pure non-catalytic U1-binding interface residue has been defined in published literature or sampled in public cohorts (0 carriers of K117 across 9,520 TCGA tumours, 1,009 CCLE runs, and the archive, and 0 biallelic damaging variants in the non-catalytic C-terminal lobe), so separating catalysis from protein binding calls for designed catalytic-dead alleles. Second, biallelic damaging alleles inside the catalytic domain (*n* = 7 in TCGA, minimum +0.129) phenocopy biallelic truncations within ±0.10 log odds (TOST equivalent: +0.191 vs +0.208, completely separated from biallelic benign maximum +0.057) and reproduce the four-rung helix ladder (2.16× vs 2.10×), while identifying an unphased candidate second hit (catalytic E312K at 33% AF alongside a stop-creating deletion C240_E246delins* at 23% AF) in one of the two elevated retained-copy TCGA tumours (TCGA-CF-A9FL-01, interaction +0.155, score +9.0; direct phasing is required to distinguish *trans* from *cis*). Across cohorts excluding outcome-selected archive cases and restricted to predicted-damaging variants, active-site/cap-pocket alleles (0.72×) and other predicted-damaging alleles (0.74×, including catalytic-domain non-site damaging alleles at 0.99× overall) show similar point estimates, and one out-of-domain damaging variant (SKCM F510I, +0.135, 0.65×) also exceeded its intact ceiling; thus public alleles establish the necessity of the intact 2*^′^*-O-MTase catalytic domain and nominate the residues for matched rescue assays that resolve catalysis from domain folding and binding.

---

**Figure S1:**
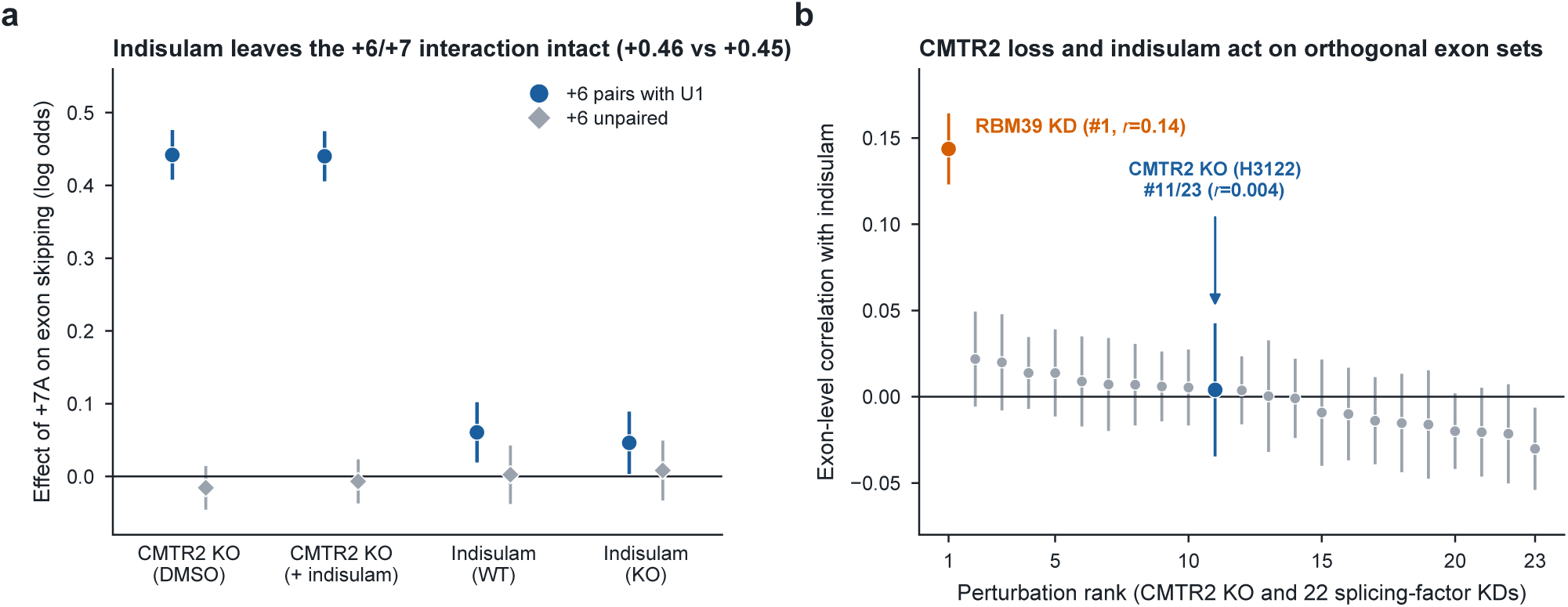
CMTR2 loss and indisulam act on orthogonal sets of exons. **a**, Effect of +7A on exon skipping in A549 *CMTR2* knockout versus wild-type cells with DMSO or indisulam, and effect of indisulam alone in wild-type and knockout cells (95% CI). The +6/+7 interaction is unchanged by indisulam (+0.46 without drug vs +0.45 with drug; difference +0.01 *±* 0.02, *z* = 0.4). **b**, Exon-level correlation between indisulam in wild-type A549 cells and each of 23 independent perturbations (CMTR2 knockout in H3122 and 22 splicing-factor knockdowns). RBM39 (*RNPC2*) knockdown ranks first (*r* = 0.14, *z* = 13.7), whereas CMTR2 knockout ranks 11th (*r* = 0.004, *z* = 0.2).

**Figure S2:**
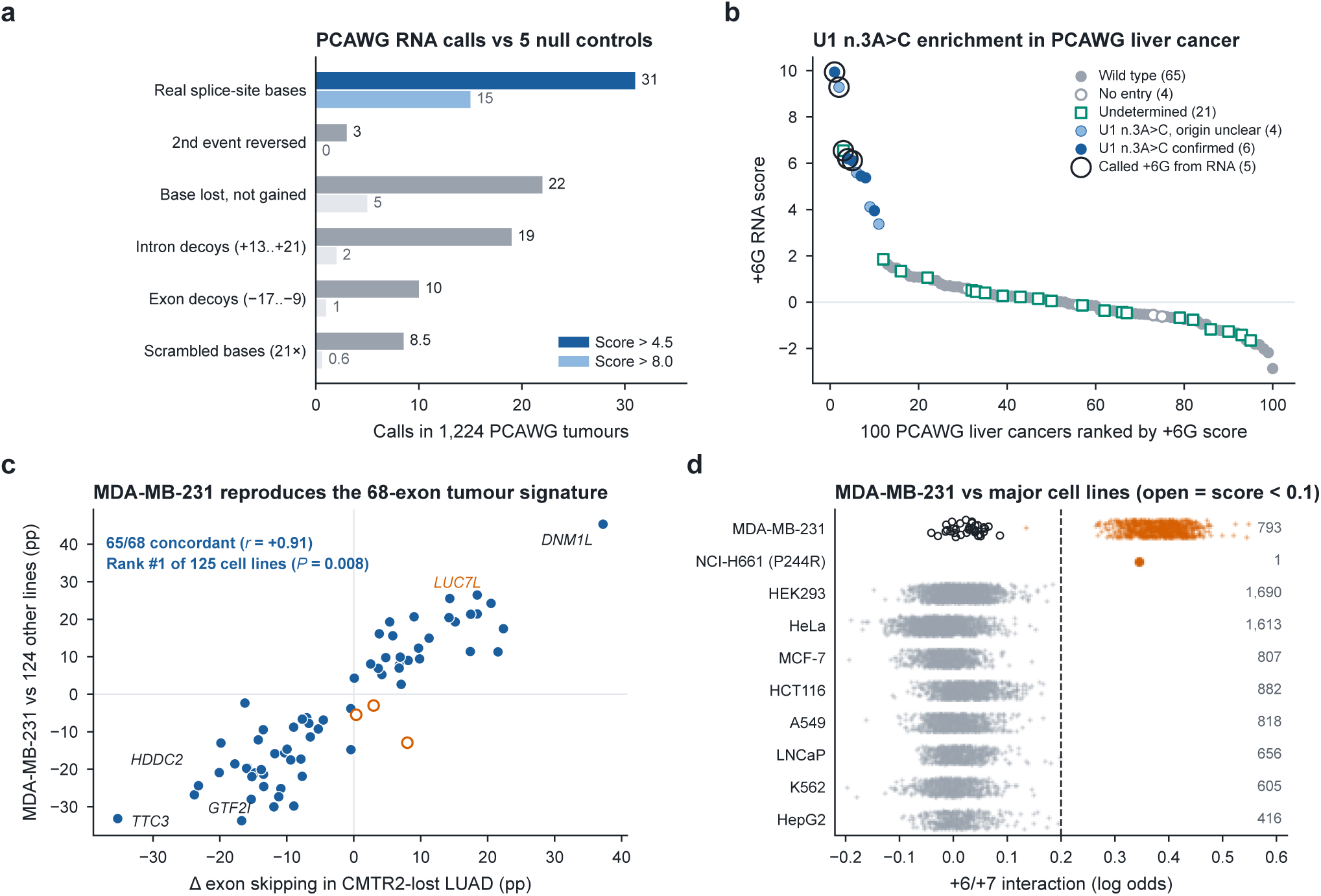
PCAWG blind U1 base decoding and MDA-MB-231 archive validation. **a**, Number of PCAWG calls across 1,224 tumours using real 5*^′^* splice-site bases versus five negative controls at thresholds *>* 4.5 (dark) and *>* 8.0 (light). **b**, 100 PCAWG liver cancers ranked by RNA +6G score and coloured by U1 DNA genotype (Shuai *et al.*); circles mark five tumours called purely from RNA. **c**, Concordance of the 68 core CMTR2-regulated exons between TCGA lung adenocarcinomas and MDA-MB-231 versus 124 other cell lines in recount3 (65/68 concordant, *r* = +0.91, rank #1 of 125 lines, empirical *P* = 0.008). **d**, +6/+7 interaction across major human cell lines in the archive; open circles in MDA-MB-231 indicate runs with values *<* 0.1 whose RNA genotypes in five tested studies did not match MDA-MB-231.

**Supplementary Table S1.** Public datasets and accessions.

| **Dataset** | **Accession / Source** | **Primary Role** |
|---|---|---|
| TCGA (7,733 tumours, 18 cancer types) | recount3; MC3; ABSOLUTE | Discovery (Half A/B), recessive switch, al-lele classes |
| A549 (3 clones) & H3122 (2 clones), CMTR2 KO | PRJDB18501 | +6/+7 interaction, HBond benchmark, core exons |
| A549 ± indisulam (WT & KO clone 1) | PRJDB18501 (DRR583826–831, 844–849) | Indisulam orthogonality test |
| Mouse LLC *Cmtr2* KO (3 clones) | PRJDB18501 (DRR583850–861) | Cross-species KO, wobble, register, first-intron |
| HEK293T *CMTR2* KO (4 v 4 libraries) | GSE196043 (SRR18074808, 810–816) | Chemically confirmed U1 cap2-null valida-tion |
| Mouse E8.5, E9.5 embryos & yolk sac | GSE271281 | *In vivo* embryonic validation & wobble test |
| Mouse E7.5 *Cmtr2*/*Cmtr1* KO; HAP1 *CMTR1* KO | GSE235348 | Second-lab embryo replication; cap1 CMTR1 specificity |
| JVM3, HG3, MEC1 with and without U1 n.3A>C | GSE134197 | Adjacent U1 nt 3 calibration & shifted +7G test |
| 22 splicing-factor KDs (GM19238) | GSE52834 (SRP033393) | Perturbation specificity & indisulam control |
| METTL3 & WTAP knockdowns | GSE50582 (SRP029515); GSE70061 (SRP059692); GSE95372 (SRP100709) | m<sup>6</sup>A enzyme specificity |
| FTO knockout and knockdown | GSE79577 (SRP072286); GSE129842 (SRP192637); GSE78040 (SRP070463) | Cap m<sup>6</sup>Am/m<sup>6</sup>A eraser specificity |
| PCIF1, LARP7, TGS1 & MePCE loss | GSE120229 (SRP162223); GSE126682 (SRP186163); GSE189413 (SRP347442); SRP564426 | Cap and snRNA enzyme specificity |
| U1C knockdown; U1 antisense block | GSE42485 (SRP017294); GSE103252 (SRP116552) | U1 snRNP specificity |
| PRPF8 & PRPF38A knockdown; E7107 | GSE90519 (SRP093921) | Core-spliceosome specificity |
| CCLE / DepMap (1,009 RNA runs; DNA/CN) | recount3; DepMap 24Q2 | DNA-defined cell-line switch & 4-rung helix ladder |
| CPTAC lung cohorts & pan-cancer pro-teomics | CPTAC v1.2; Nusinow/ProCan | Independent lung cohort; 6/68 NMD pro-teome switch |
| Swedish lung cancers (*n* = 199; 198 evaluable) | GSE81089 (SRP074349) | Independent junction-read lung cohort |
| Stanford lung cancers (*n* = 98 usable) | GSE103584 (SRP117020) | Independent lung cohort, shallow depth |
| PCAWG tumours (*n* = 1,224 with RNA) | PCAWG open release; Shuai/Nadeu | Blind RNA-to-U1 base decoding |
| Human RNA archive (6,939 studies, 88,010 runs) | recount3 (SRA) | MDA-MB-231, archive catalytic hits, 1-C metabolism |

**Supplementary Table S2.** The +6/+7 interaction across every analysed dataset.

| **Dataset** | **Exons** | **+7A (+6 paired)** | **+7A (+6 unpaired)** | **Interaction** | *z* |
|---|---|---|---|---|---|
| A549 knockout (3 clones) | 6,162 | +0.42 | 0.00 | +0.42 | 10.0 |
| A549 knockout, clone 1 | 3,907 | +0.45 | −0.03 | +0.48 | 9.2 |
| A549 knockout, clone 2 | 3,950 | +0.48 | −0.05 | +0.53 | 10.6 |
| A549 knockout, clone 3 | 3,874 | +0.41 | +0.05 | +0.37 | 7.3 |
| H3122 knockout (2 clones) | 3,086 | +0.36 | −0.02 | +0.38 | 7.2 |
| H3122 knockout, clone 1 | 2,208 | +0.40 | −0.04 | +0.45 | 7.7 |
| H3122 knockout, clone 2 | 2,246 | +0.29 | −0.04 | +0.34 | 5.5 |
| A549 KO clone 1 (new libraries) | 14,616 | +0.44 | −0.02 | +0.46 | 18.9 |
| A549 KO clone 1 (+ indisulam) | 15,186 | +0.44 | −0.01 | +0.45 | 18.5 |
| HEK293T KO (cap2-null) | 8,541 | +0.43 | −0.01 | +0.45 | 14.9 |
| HEK293T wild-type split (control) | 4,800 | +0.03 | +0.01 | +0.02 | 0.8 |
| Mouse LLC KO (3 clones) | 7,440 | +0.51 | +0.02 | +0.49 | 14.2 |
| Mouse LLC KO, clone 1 | 6,434 | +0.50 | +0.01 | +0.49 | 12.9 |
| Mouse LLC KO, clone 2 | 6,362 | +0.53 | 0.00 | +0.53 | 13.8 |
| Mouse LLC KO, clone 3 | 6,414 | +0.51 | +0.02 | +0.49 | 11.1 |
| Mouse LLC wild-type split (control) | 5,029 | +0.01 | +0.01 | 0.00 | −0.1 |
| Mouse embryo E8.5 | 2,960 | +0.50 | −0.01 | +0.51 | 9.1 |
| Mouse embryo E9.5 | 2,976 | +0.48 | +0.05 | +0.43 | 7.4 |
| Mouse yolk sac E9.5 | 2,921 | +0.51 | −0.04 | +0.55 | 8.9 |
| Mouse embryo E7.5 (2nd lab) | 1,533 | +0.43 | +0.13 | +0.30 | 3.3 |
| TCGA LUAD (17 patients, 20 samples) | 12,354 | +0.25 | −0.02 | +0.27 | 19.7 |
| TCGA SKCM (2 patients) | 14,232 | +0.33 | −0.03 | +0.35 | 13.8 |
| TCGA LUSC (2 patients) | 17,684 | +0.18 | +0.01 | +0.17 | 8.7 |
| TCGA HNSC (1 patient) | 15,609 | +0.19 | −0.01 | +0.20 | 7.8 |
| TCGA BLCA (1 patient) | 10,352 | −0.02 | 0.00 | −0.02 | −0.6 |
| TCGA BRCA (1 patient) | 11,510 | +0.18 | +0.03 | +0.15 | 4.0 |
| Five other TCGA cancers joined (7 patients) | – | +0.19 | 0.00 | +0.19 | 16.0 |

*z*, locus-level precision from a 250-kb block bootstrap across exons; biological replication is given by the number of clones, patients, and cohorts. TCGA groups are defined by DNA alone (truncation with no remaining intact copy versus no *CMTR2* mutation and both alleles present).

**Supplementary Table S3.**
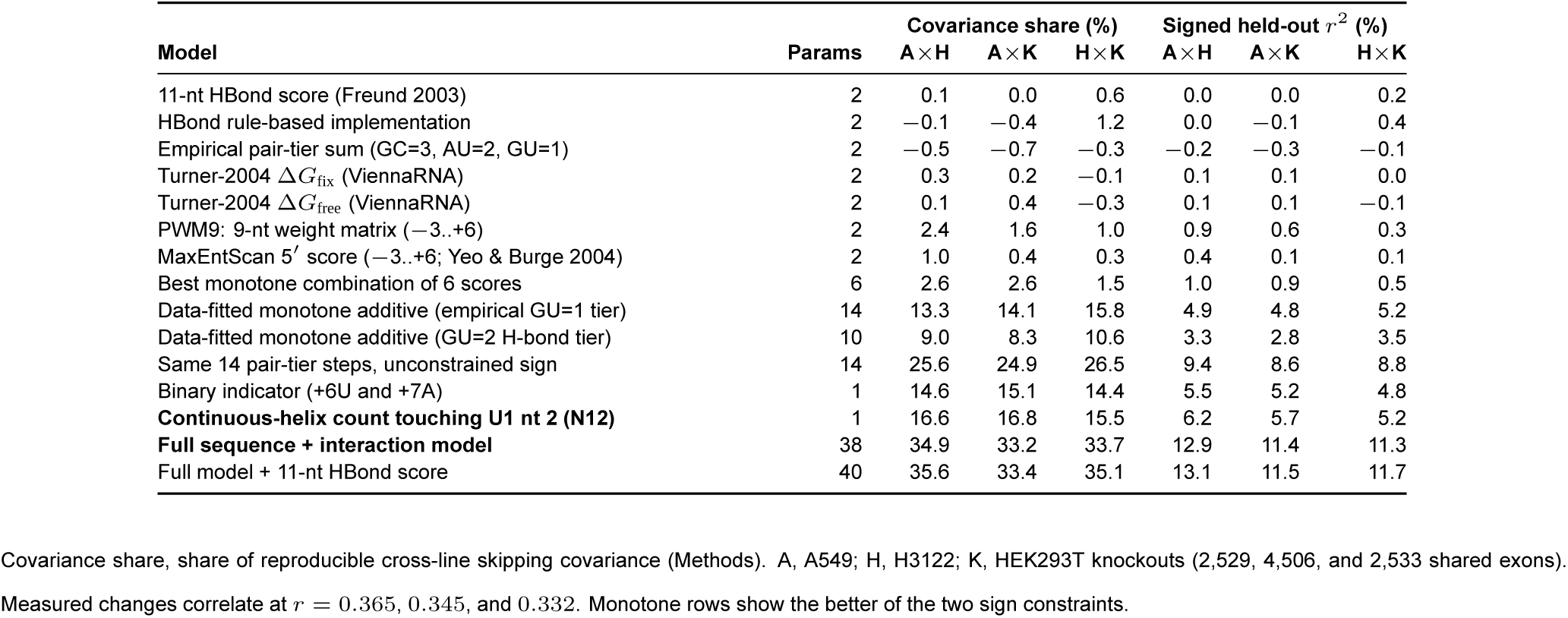
11-nt HBond and additive strength-score benchmark.

|  |  | **Covariance share (%)** |  |  | **Signed held-out *r*<sup>2</sup> (%)** |  |  |
| **Model** | **Params** | **A×H** | **A×K** | **H×K** | **A×H** | **A×K** | **H×K** |
|---|---|---|---|---|---|---|---|
| 11-nt HBond score (Freund 2003) | 2 | 0.1 | 0.0 | 0.6 | 0.0 | 0.0 | 0.2 |
| HBond rule-based implementation | 2 | −0.1 | −0.4 | 1.2 | 0.0 | −0.1 | 0.4 |
| Empirical pair-tier sum (GC=3, AU=2, GU=1) | 2 | −0.5 | −0.7 | −0.3 | −0.2 | −0.3 | −0.1 |
| Turner-2004 Δ*G*<sub>fix</sub> (ViennaRNA) | 2 | 0.3 | 0.2 | −0.1 | 0.1 | 0.1 | 0.0 |
| Turner-2004 Δ*G*<sub>free</sub> (ViennaRNA) | 2 | 0.1 | 0.4 | −0.3 | 0.1 | 0.1 | −0.1 |
| PWM9: 9-nt weight matrix (−3..+6) | 2 | 2.4 | 1.6 | 1.0 | 0.9 | 0.6 | 0.3 |
| MaxEntScan 5′ score (−3..+6; Yeo & Burge 2004) | 2 | 1.0 | 0.4 | 0.3 | 0.4 | 0.1 | 0.1 |
| Best monotone combination of 6 scores | 6 | 2.6 | 2.6 | 1.5 | 1.0 | 0.9 | 0.5 |
| Data-fitted monotone additive (empirical GU=1 tier) | 14 | 13.3 | 14.1 | 15.8 | 4.9 | 4.8 | 5.2 |
| Data-fitted monotone additive (GU=2 H-bond tier) | 10 | 9.0 | 8.3 | 10.6 | 3.3 | 2.8 | 3.5 |
| Same 14 pair-tier steps, unconstrained sign | 14 | 25.6 | 24.9 | 26.5 | 9.4 | 8.6 | 8.8 |
| Binary indicator (+6U and +7A) | 1 | 14.6 | 15.1 | 14.4 | 5.5 | 5.2 | 4.8 |
| **Continuous-helix count touching U1 nt 2 (N12)** | 1 | 16.6 | 16.8 | 15.5 | 6.2 | 5.7 | 5.2 |
| **Full sequence + interaction model** | 38 | 34.9 | 33.2 | 33.7 | 12.9 | 11.4 | 11.3 |
| Full model + 11-nt HBond score | 40 | 35.6 | 33.4 | 35.1 | 13.1 | 11.5 | 11.7 |

Covariance share, share of reproducible cross-line skipping covariance (Methods). A, A549; H, H3122; K, HEK293T knockouts (2,529, 4,506, and 2,533 shared exons). Measured changes correlate at *r* = 0.365, 0.345, and 0.332. Monotone rows show the better of the two sign constraints.

**Supplementary Table S4.** Continuous-helix four-rung ladder (+7A effect by flanking pairs)

| **Dataset** | **+6 & +8 paired** | **+6 paired only** | **+8 paired only** | **Neither** | **Rung1/Rung2** |
|---|---|---|---|---|---|
| A549 CMTR2 KO (3 clones) | +0.610 (14.4) | +0.294 (8.3) | +0.007 (0.1) | −0.013 (−0.4) | 2.07× |
| H3122 CMTR2 KO (2 clones) | +0.494 (7.8) | +0.259 (5.0) | +0.066 (0.9) | −0.066 (−1.5) | 1.91× |
| HEK293T CMTR2 KO (cap2-null) | +0.598 (16.5) | +0.328 (10.7) | +0.024 (0.5) | −0.035 (−1.4) | 1.82× |
| Mouse LLC *Cmtr2* KO (3 clones) | +0.741 (16.8) | +0.381 (12.8) | +0.070 (1.5) | −0.005 (−0.2) | 1.94× |
| **Pooled, four KO lines** | **+0.624** (28.4) | **+0.330** (19.1) | **+0.039** (1.5) | −**0.025** (−1.7) | **1.89**× |
| TCGA LUAD (20 lost) | +0.348 (19.7) | +0.199 (15.9) | −0.015 (−1.0) | −0.026 (−2.6) | 1.74× |
| CCLE MDA-MB-231 (hom. trunc.) | +0.369 | +0.232 | 0.000 | −0.026 | 1.59× |
| CCLE NCI-H1915 (hom. trunc.) | +0.361 | +0.179 | −0.014 | −0.070 | 2.02× |
| CCLE NCI-H1373 (hom. trunc.) | +0.358 | +0.205 | −0.011 | +0.012 | 1.75× |
| CCLE NCI-H661 (hom. P244R) | +0.226 | +0.092 | −0.015 | −0.044 | 2.47× |
| CCLE het. trunc. mean (*n* = 4, control) | −0.013 | +0.009 | −0.020 | 0.000 | – |

**Supplementary Table S5.** Shifted-register effects under the alignment-derived bulge classifier.

| **Dataset / Contrast** | **Sites** | **Shifted (+7U)** | **Straight (+7U)** | **Difference** | **Shifted (+7≠U)** |
|---|---|---|---|---|---|
| A549 CMTR2 KO | 71 v 114 | +0.418 (+4.3) | +0.039 (+0.8) | +0.379 (+3.6) | −0.035 (−0.5) |
| HEK293T CMTR2 KO (cap2-null) | 87 v 150 | +0.337 (+3.8) | +0.036 (+0.9) | +0.301 (+3.0) | −0.002 (0.0) |
| Mouse LLC *Cmtr2* KO (3 clones) | 118 v 179 | +0.425 (+5.8) | −0.009 (−0.2) | +0.434 (+5.1) | −0.093 (−1.5) |
| H3122 CMTR2 KO (exploratory, min cell 37) | 37 v 65 | +0.310 (+2.6) | 0.000 (0.0) | +0.310 (+2.3) | −0.023 (−0.2) |
| TCGA LUAD (20 lost) | 116 v 247 | +0.234 (+5.4) | +0.021 (+1.4) | +0.213 (+4.6) | −0.033 (−1.3) |
| **Pooled, 3 testable KOs (A549, HEK293T, LLC)** | – | **+0.397** (+8.1) | **+0.021** (+0.8) | **+0.378** (+6.9) | −**0.041** (−1.1) |
| **U1 n.3A>C, 3 leukaemia lines (+7G)** | 260 v 912 | −**0.251** (−4.5) | **+0.022** (+1.2) | −**0.272** (−4.9) | – |
| 5 non-LUAD cancers pooled (+8G vs C,U) | – | −0.091 (−2.8) | −0.012 (−0.9) | −0.082 (−2.3) | +0.007 (+0.3) |
| TCGA LUAD, 20 lost (+8G vs C,U) | – | −0.123 (−3.3) | −0.012 (−0.8) | −0.111 (−2.8) | +0.045 (+1.9) |
| HEK293T CMTR2 KO (+8G vs C,U) | – | −0.247 (−3.2) | +0.015 (+0.4) | −0.262 (−3.2) | +0.063 (+0.9) |
| Mouse LLC *Cmtr2* KO, 3 clones (+8G vs C,U) | – | −0.242 (−2.6) | −0.010 (−0.2) | −0.232 (−2.3) | +0.069 (+1.1) |
| A549 CMTR2 KO (exploratory, +8G vs C,U) | – | −0.290 (−3.0) | +0.001 (0.0) | −0.291 (−2.8) | +0.116 (+1.7) |

Estimates in log odds (*z*). Positions +7 and +8 were withheld from register assignment. Exploratory, minimum cell below 40 exons. The +8A contrasts in knockouts and LUAD had been examined with the initial index; the +8G and +7G contrasts are new predictions of the pairing geometry (Supplementary Note 1).

**Supplementary Table S6.** Allelic equivalence across CMTR2 residue classes (TCGA and multi-cohort)

| **Allele class (*a priori* structural sets)** | *n* | **Mean int. / Frac.** | **90% CI / Above intact max** | **Verdict** |
|---|---|---|---|---|
| TCGA biallelic truncations (reference) | 24 | +0.208 | 22/24 above intact ceiling | Reference |
| TCGA biallelic catalytic-domain damaging | 7 | +0.191 | Δ = −0.017 [−0.076, +0.042]; 7/7 | Equivalent (±0.10) |
| TCGA biallelic predicted-benign missense | 7 | +0.027 | Δ = −0.181 [−0.238, −0.125]; 0/7 | Clearly weaker |
| TCGA retained-copy predicted-damaging | 11 | +0.005 | 1/11 above intact ceiling | Flat / recessive |
| TCGA held-out intact tumours | 300 | +0.002 | range [−0.121, +0.121] | Baseline |
| Multi-cohort active site or cap pocket (all) | 7 | 0.92× trunc. | 90% CI [0.80, 1.05] | Comparable (0.6–1.4) |
| Multi-cohort catalytic-domain non-site damaging | 6 | 0.99× trunc. | 90% CI [0.87, 1.14] | Comparable |
| Multi-cohort non-archive damaging: site vs other | 4 / 8 | 0.72× / 0.74× | Unselected damaging alleles | Domain-level effect |
| Multi-cohort outside catalytic domain (damaging) | 3 | 0.28× trunc. | F510I 0.65, L346P 0.23, K80E −0.04 | Heterogeneous |
| Multi-cohort benign missense (TCGA + CCLE HT115) | 8 | 0.12× trunc. | 0/8 above intact ceiling | Clearly weaker |
| Pure non-catalytic U1-binding interface | 0 | – | K117 overlaps active site | No public allele |

**Supplementary Table S7.** NMD-switch exons (CPTAC proteome) and ten-exon targeted panel.

| **Part A: Six NMD-switch exons among the 68 core CMTR2-regulated exons (55-nt rule).** |  |  |  |  |  |  |  |  |
| **Gene** | **5′ss (−3..+8)** | **Len (nt)** | **PTC isoform** | **A549 (pp)** | **LUAD (pp)** | **MDA (pp)** | **Pred.** | **CPTAC** *t* |
|---|---|---|---|---|---|---|---|---|
| *LUC7L* | GCC\|GUGAGUCA | 70 | Included (poison) | +10.4 | +20.5 | +24.2 | ↑ protein | +7.65 |
| *HDDC2* | GAG\|GUCAGUGU | 103 | Skipped | −21.5 | −23.2 | −24.4 | ↑ protein | +4.27 |
| *NBN* | ACU\|GUAAGUCA | 50 | Included (poison) | +14.4 | +2.5 | +8.1 | ↑ protein | +2.86 |
| *GGCT* | UGA\|GUAGGUGG | 146 | Skipped | −11.4 | −7.9 | −17.3 | ↑ protein | +1.25 |
| *CUTC* | CAG\|GUAUUUAU | 28 | Skipped | +28.8 | +14.3 | +25.5 | ↓ protein | −0.68 |
| *ATF2* | CUG\|GUUAGUAU | 97 | Skipped | +24.6 | +14.2 | +20.4 | ↓ protein | +0.74 |
| **Part B: Ten-exon targeted scoring panel for CMTR2 loss.** |  |  |  |  |  |  |  |  |
| **Gene** | **Exon (hg38)** | **Strand** | **Len** | **A549** | **H3122** | **LUAD** | **Usual skip** |  |
| *GTF2I* | chr7:74,718,879-74,718,941 | + | 63 | −16 | −20 | −24 | 67% |  |
| *MTDH* | chr8:97,699,754-97,699,852 | + | 99 | +10 | +24 | +17 | 13% |  |
| *HDDC2* | chr6:125,298,714-125,298,816 | − | 103 | −21 | −28 | −23 | 45% |  |
| *APLP2* | chr11:130,137,256-130,137,291 | + | 36 | −25 | −22 | −18 | 85% |  |
| *SPATS2L* | chr2:200,439,122-200,439,328 | + | 207 | −19 | −8 | −20 | 63% |  |
| *NAP1L4* | chr11:2,949,227-2,949,264 | − | 38 | −31 | −13 | −13 | 85% |  |
| *PDZD11* | chrX:70,289,522-70,289,593 | − | 72 | −13 | −29 | −10 | 90% |  |
| *KTN1* | chr14:55,673,172-55,673,255 | + | 84 | −13 | −16 | −17 | 59% |  |
| *FXR1* | chr3:180,975,313-180,975,404 | + | 92 | −17 | −19 | −15 | 66% |  |
| *BRD8* | chr5:138,159,555-138,159,599 | − | 45 | +25 | +39 | +18 | 47% |  |

NMD susceptibility is predicted from the 55-nt rule. The human *LUC7L* exon and its mouse counterpart differ by one inserted base (70 vs 71 nt) and share the same 5′ splice site.
Panel score: mean standardized log-odds change over the ten exons, signed by direction and expressed as a robust *z* within each cohort. At *z* ≥ 4 it called 5 of 7 biallelic truncations outside lung adenocarcinoma versus 14 of 4,776 intact tumours (0.3%), and 15 of 17 in lung adenocarcinoma, the tumour set used to choose the exons; the three Swedish truncations ranked 2, 3, and 4 of 198 (AUC 0.995).

**Supplementary Table S8.** Validation denominators, contingency tables, and TCGA cohort key.

| **Part A: Contingency tables at each fixed threshold.** |  |  |  |  |  |  |
| **Cohort** | **Reference class** | **TP** | **FN** | **FP** | **TN** | **Sensitivity / specificity** |
|---|---|---|---|---|---|---|
| TCGA Half B, held out (*n* = 3,966; 3,717 with exome) | Truncating carriers | 14 | 8 | 9 | 3,686 | 64% / 99.8% |
| TCGA Half B, held out | Biallelic truncations | 12 | 1 | 11 | 3,693 | 92% / 99.7% |
| TCGA LUAD, development | Biallelic truncation vs no mutation | 16 | 1 | 0 | 483 | 94% / 100% |
| TCGA LUSC, development | Biallelic truncation vs no mutation | 2 | 0 | 4 | 464 | 100% / 99.1% |
| Sweden, uniform 16M spots (198 evaluable) | Truncation in RNA reads | 3 | 0 | 5 | 190 | 100% / 97.4%; AUC 0.995 |
| Sweden, up to 40M spots | Qualifying variant, 8 called vs 16 matched uncalled | 7 | 0 | 1 | 16 | *P* = 2.3 × 10<sup>−5</sup> |
| CPTAC lung (218 tumours; 216 with DNA) | Truncation | 1 | 3 | 0 | 212 | 25% / 100%; rank *P* = 0.0013 |
| Stanford (98 usable) | No matched genotype | – | – | – | – | 0 calls |
| CCLE (DNA-defined, above wild-type maximum) | Homozygous truncation vs 4 heterozy-gous and 381 wild-type | 3 | 0 | 0 | 385 | *P* = 0.029 |
| Archive, non-MDA-MB-231 cases | Qualifying variant, 9 called vs 18 matched | 6 | 1 | 3 | 17 | *P* = 0.002 |
| **Part B: Held-out recount3 archive (71,887 runs, 4,664 studies).** |  |  |  |  |  |  |
| **Group** | **Called / total** | **Fraction** |  |  |  |  |
| MDA-MB-231 runs | 636 / 707 | 90.0% |  |  |  |  |
| MDA-MB-231 studies with at least one called run | 88 / 94 | 93.6% |  |  |  |  |
| MDA-MB-231 studies with median interaction ≥ 0.20 | 89 / 94 | 94.7% |  |  |  |  |
| Runs from 105 other cell lines with ≥ 20 runs (both calls are BT-474 runs genotyped as MDA-MB-231) | 2 / 13,603 | 0.015% |  |  |  |  |
| Runs from all 532 other labelled cell lines (third call NCI-H661, homozygous P244R) | 3 / 15,820 | 0.019% |  |  |  |  |
| Mirrored or +8 control calls, all held-out runs | 0 / 71,887 | 0% |  |  |  |  |
| **Part C: Dependence on junction depth and tumour purity.** |  |  |  |  |  |  |
| **Setting** | **Called / lost** | **Median** *z* | **Note** |  |  |  |
| TCGA LUAD, full depth | 16 / 17 | 7.5 | 0 of 483 tumours without mutation called |  |  |  |
| TCGA LUAD, 8M / 5M junction reads | 16 / 17, 15 / 17 | 6.5, 6.1 | 1 other tumour called at each depth |  |  |  |
| TCGA LUAD, 3.5M / 2.5M | 14 / 17, 10 / 17 | 5.3, 4.1 | 0 other tumours called |  |  |  |
| TCGA LUAD, 1.5M / 1.0M | 5 / 17, 4 / 17 | 3.7, 2.7 | 0 other tumours called; below the 2.5M minimum |  |  |  |
| CPTAC LUAD and LSCC, transcript level | 1 / 4 | 2.3 | Truncated tumours: *z* = 4.0, 2.3, 2.2, 0.7 at purity 0.31, 0.34, 0.26, 0.31 (cohort median 0.33 and 0.37) |  |  |  |
| **Part D: Key to TCGA truncation-carrier counts.** |  |  |  |  |  |  |
| *n* | **Definition** |  |  |  |  |  |
| 39 | Patients with a truncating *CMTR2* mutation, all cancer types (17 in Half A, 22 in Half B) |  |  |  |  |  |
| 24 | Of these, biallelic: no remaining intact copy (11 in Half A, 13 in Half B; 17 LUAD and 7 in five other cancer types) |  |  |  |  |  |
| 15 | Of these, one intact copy retained |  |  |  |  |  |
| 20 | LUAD samples from the 17 biallelic LUAD patients (Figs. 1c, 2b, 2d, 3b–d) |  |  |  |  |  |
| 16 | Biallelic LUAD patients called by the single-tumour score at *z* ≥ 4 (of 17) |  |  |  |  |  |
| 25 | Truncated tumours with a raised signature score, used for the preference profile (Figs. 1b and 5c; 22 of them biallelic) |  |  |  |  |  |

TP, called with the reference lesion; FP, called without it (including calls supported by other *CMTR2* lesions or low *CMTR2* RNA: 3 of 9 in Half B, and the D235N tumour among the 5 in Sweden).

